# Structure and reconstitution of MARCH5 define a RING-CTE interface required for membrane protein ubiquitylation

**DOI:** 10.64898/2026.12.16.774679

**Authors:** Brian Acquaviva, Diego Granados-Villanueva, Andrew Rossow, Angella J. Kayll, Deepika Gaur, Banumathi Sankaran, Deepika Vasudevan, Kelly H. Kim, Matthew L. Wohlever

**Author notes:** These authors contributed equally (Diego Granados-Villanueva, Andrew Rossow). Co-corresponding authors Correspondence Kelly H. Kim Matthew L. Wohlever.

## Abstract

The MARCH family of membrane-anchored RING-CH E3 ubiquitin ligases play key roles in membrane protein quality control across cellular compartments, yet structural information on metazoan family members has been limited. MARCH5, the only mitochondrial member of the family, regulates mitochondrial dynamics and apoptosis and has emerged as a cancer vulnerability. How MARCH5 is organized and regulated has remained unclear. Here, we report a 4.1 Å cryo-EM structure of full-length human MARCH5 that reveals a homodimer in which the C-terminal extension (CTE) of one protomer docks onto the RING domain of the other, and a 2.4 Å crystal structure that resolves this RING-CTE interface in detail. Using a reconstituted system that exhibits physiological substrate selectivity, we show that disrupting the RING-CTE interface compromises dimer integrity and impairs ubiquitylation of Fis1, a full-length membrane protein substrate. A similar requirement for the CTE in yeast Doa10, the ortholog of MARCH6, suggests that this interface may be shared across MARCH ligases. Structure-guided mutagenesis further implicates a conserved amphipathic helix and auto-ubiquitylation in MARCH5 function, and complementation of MARCH5 knockout cells largely corroborates these findings. Together, our results identify the RING-CTE interface as important for supporting MARCH5 dimer integrity and ligase activity and provide a structural basis for developing MARCH5 inhibitors.

**Significance Statement:** E3 ubiquitin ligases tag proteins for removal or regulation, a process essential for maintaining the proteome. MARCH5 is a mitochondrial E3 ligase and a promising cancer drug target, but a lack of structural and biochemical data has hindered efforts to understand and inhibit it. Here, we determine the structure of MARCH5, which forms a dimer with the short C-terminal extension from each partner docked onto the catalytic RING domain of the other. We also reconstitute MARCH5 activity with a membrane protein substrate, revealing physiological substrate selectivity and severe loss of function when this contact is disrupted. These findings link mitochondrial E3 ligase assembly to its ability to modify a substrate and provide a foundation for designing MARCH5 inhibitors.

## Introduction

Maintaining a functional proteome requires continuous surveillance of protein folding, localization, and turnover, a network collectively referred to as proteostasis^1^. A central arm of this network is the ubiquitin-proteasome system, in which ubiquitin is activated by an E1 enzyme, transferred to an E2 conjugating enzyme, and attached to substrates by an E3 ligase, which provides much of the pathway’s specificity^2^. RING E3 ligases, the largest class, act as scaffolds that bind an E2-ubiquitin conjugate and orient it for direct ubiquitin transfer to the substrate^3,4^. Membrane proteins pose a particular challenge for this machinery because the features that allow E3 ligases to distinguish aberrant from properly folded transmembrane domains (TMDs) lie within the hydrophobic interior of the lipid bilayer^5^. Dedicated membrane-embedded E3 ligases have evolved to meet this need, but our mechanistic understanding is limited due to technical challenges of structural studies and reconstitution of aggregation-prone membrane proteins.

A prominent group of these enzymes is the MARCH (membrane-associated RING-CH) family, whose eleven mammalian members share an N-terminal RING-CH domain and multiple transmembrane helices^6,7^. MARCH E3 ligases localize to diverse membranes and regulate immunity, trafficking, and quality control^8,9^, yet no experimental structure exists for any metazoan family member. The closest reference is the cryo-EM structure of yeast Doa10, the ortholog of human MARCH6, which shows how a RING-CH E3 is organized at the membrane and suggests a role for its C-terminal region in activity^10,11^. Whether these features extend to other MARCH ligases remains unknown.

This gap is especially consequential for mitochondria, which play central roles in energy production, metabolism, and apoptosis^12–14^. The outer mitochondrial membrane (OMM) serves as the interface between the organelle and the cytosol. Consequently, most ubiquitylation occurs on the OMM and governs mitochondrial dynamics, mitophagy, and cell death^15^. Failure of mitochondrial quality control is linked to neurodegeneration and cancer^16^. Parkin, MUL1, and MARCH5 (also known as MITOL) are the principal mitochondria-localized E3 ligases, and MARCH5 is the only MARCH family member at this organelle^17–19^. Predictably, deletion of MARCH5 in human cells results in increased mitochondrial defects^20^. MARCH5 regulates substrates including Fis1, mitofusins, and the BCL-2 family member MCL1^19,21–27^, and it has emerged as a cancer vulnerability. MARCH5 is conditionally essential when the mitochondrial AAA+ ATPase ATAD1 is deleted, which occurs in ∼25% of prostate tumors, making MARCH5 a promising new target for chemotherapy^16^. Developing MARCH5 inhibitors requires understanding how MARCH5 is assembled and regulated, yet studies of its activities have been conducted almost exclusively in cells with few biochemical studies of the purified, full-length protein.

Here, we report a 4.1 Å cryo-EM structure of full-length human MARCH5, the first of a metazoan MARCH E3 ligase, which reveals a homodimer in which the C-terminal extension (CTE) of each protomer docks onto the RING domain of the other protomer. A 2.4 Å crystal structure of the RING-CTE complex resolves this interface in detail. Using an *in vitro* ubiquitylation assay with the physiological substrate Fis1 and structure-guided mutagenesis, we show that MARCH5 activity depends on its CTE, a conserved amphipathic helix, and a set of auto-ubiquitylation sites. Complementation of MARCH5 knockout cells supports these findings *in vivo*. Together, our results establish a structural and biochemical framework for MARCH5 regulation and for understanding membrane-embedded E3 ligases more broadly.

## Results

### Cryo-EM structure of MARCH5 homodimer

To determine the structure of intact human MARCH5, we expressed the full-length protein (residues 1-278), encompassing the RING domain, transmembrane region, and CTE **(Figure 1A & B)**, with an N-terminal His_6_-MBP tag. We expressed the protein in *E. coli* LOBSTR-BL21(DE3)^28^ cells to reduce co-purification of endogenous proteins during nickel-affinity chromatography. MARCH5 was solubilized from isolated membranes in *n*-dodecyl-β-D-maltoside (DDM) and purified by Ni-NTA affinity chromatography followed by size-exclusion chromatography (SEC). MARCH5 eluted as a single peak, and fractions across this peak showed a predominant band at approximately 70 kDa by SDS PAGE, consistent with the expected mass of His_6_-MBP-MARCH5 **(Figure S1A & B)**. We used these fractions for single-particle cryo-EM analysis.

**Figure 1:**
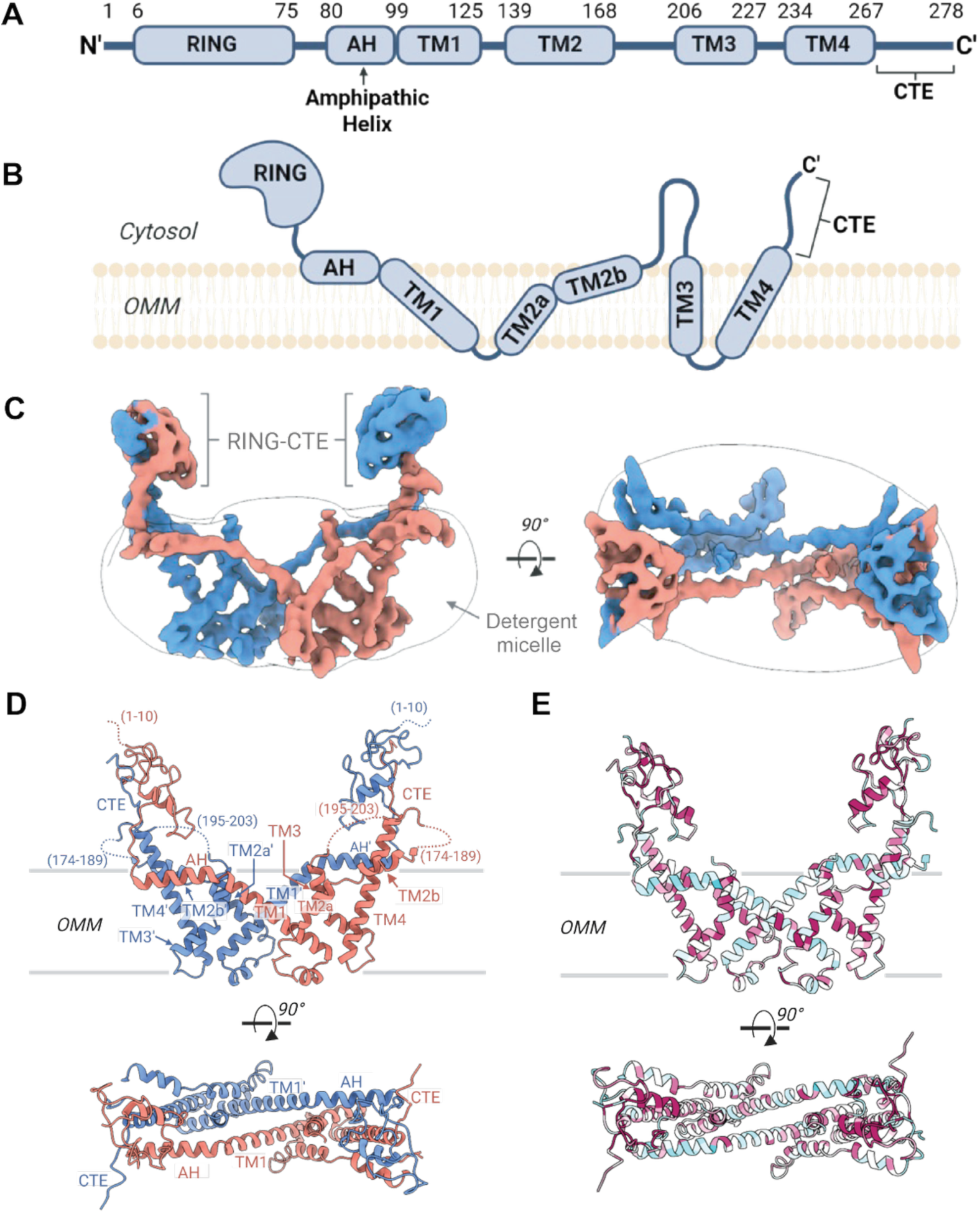
Cryo-EM structure of MARCH5 homodimer. A) Domain organization of human MARCH5 monomer, showing the N-terminal RING-CH domain (RING), amphipathic helix (AH), four transmembrane helices (TM1-TM4), and C-terminal extension (CTE). Numbers indicate amino acid residue boundaries. B) Membrane topology of MARCH5 in the outer mitochondrial membrane (OMM), with both the N-terminal RING domain and the CTE facing the cytosol. C) Cryo-EM density map of the MARCH5 homodimer shown in two orthogonal views, with individual protomers colored blue and salmon. The RING-CTE complexes and detergent micelle are indicated. D) Cartoon representation of the MARCH5 homodimer viewed parallel to the membrane plane (top) and from the cytosol (bottom). Protomers are colored as in panel C. E) Sequence conservation mapped onto the MARCH5 structure in the same orientations as in panel D. Residues are colored from cyan (least conserved) to magenta (most conserved).

After several rounds of 3D classification with the flexible MBP tags masked out, we obtained a cryo-EM reconstruction of full-length MARCH5 at an overall resolution of 4.1 Å **(Figure S2A-B, Table S1)**. Given the moderate resolution of the map, we used an AlphaFold prediction to guide model building. Our structure shows that MARCH5 assembles into a twofold-symmetric homodimer **(Figure 1C & D)**. The membrane-embedded core comprises eight transmembrane helices, four from each protomer. Two lobes project from the core into the cytosol, each formed by the N-terminal RING domain of one protomer and the CTE of the other **(Figure 1B-D)**.

Each MARCH5 protomer contributes its N-terminal RING domain (residues 6-75) to one cytosolic lobe. A short linker (residues 76-79) connects the RING domain to an amphipathic helix that lies nearly parallel to the cytosolic membrane surface **(Figure 1B-D)**. At Proline 98, the helix bends by approximately 45° into the first transmembrane helix (TM1). Together with TM2, TM1 forms the first of two transmembrane hairpins, with TM3 and TM4 forming the second **(Figure 1B)**. The chain emerges from TM4 on the cytosolic side of the membrane, where the CTE (residues 267-278) extends approximately 35 Å into the cytosol and joins the RING domain of the opposing protomer to form the second lobe.

To form the dimer, the two protomers associate both within the membrane and on its cytosolic face. Of the approximately 5,000 Å² of surface buried at the dimer interface, roughly 30% lies within the membrane and 70% on the cytosolic face **(Figure S1C)**. Residues lining the interface are well conserved among MARCH5 orthologs **(Figure 1E)**. Within the membrane, the first transmembrane helix (TM1) of each protomer packs against TM1 and TM3 of its partner **(Figure 1B-D)**. The two TM1 helices cross near the middle of the bilayer. At the cytosolic membrane surface, an amphipathic helix bends at Proline 98 into TM1. This junction packs against the cytosolic end of TM3 in the opposing protomer.

On the cytosolic face, the CTE of each protomer docks into a groove on the RING domain of its partner, forming two reciprocal RING-CTE interfaces **(Figure 1C & D)**. Each RING domain is therefore connected to its own transmembrane core through the amphipathic helix and held in place by the C-terminus of the opposing protomer. The density in this region agrees well with the overall arrangement of the RING domain and CTE in the AlphaFold model **(Figure 1C & D)**. However, the local resolution of approximately 5.5 Å in the RING domains limits assignment of individual side-chain contacts **(Figure S2C)**. This lower resolution relative to the transmembrane core also suggests that the cytosolic RING-CTE lobes are conformationally more mobile than the membrane-embedded core.

### In vitro reconstitution of MARCH5 ubiquitylation activity with membrane protein substrates

We sought to reconstitute MARCH5 ubiquitylation activity using the OMM tail-anchored protein Fis1 as a model substrate as earlier studies had shown MARCH5 interacts with Fis1 in cells^19^. To rapidly visualize auto-ubiquitylation and substrate ubiquitylation on the same gel, we adapted a sortase labeling strategy to add a fluorescein-labeled peptide to the N-terminus of MARCH5 or a Cy5-labeled peptide to the C-terminus of Fis1^29–31^. This strategy allowed us to add a single fluorescent label to each protein while avoiding complications from labeling potential ubiquitylation sites or catalytic cysteine residues **(Figure 2A)**.

**Figure 2:**
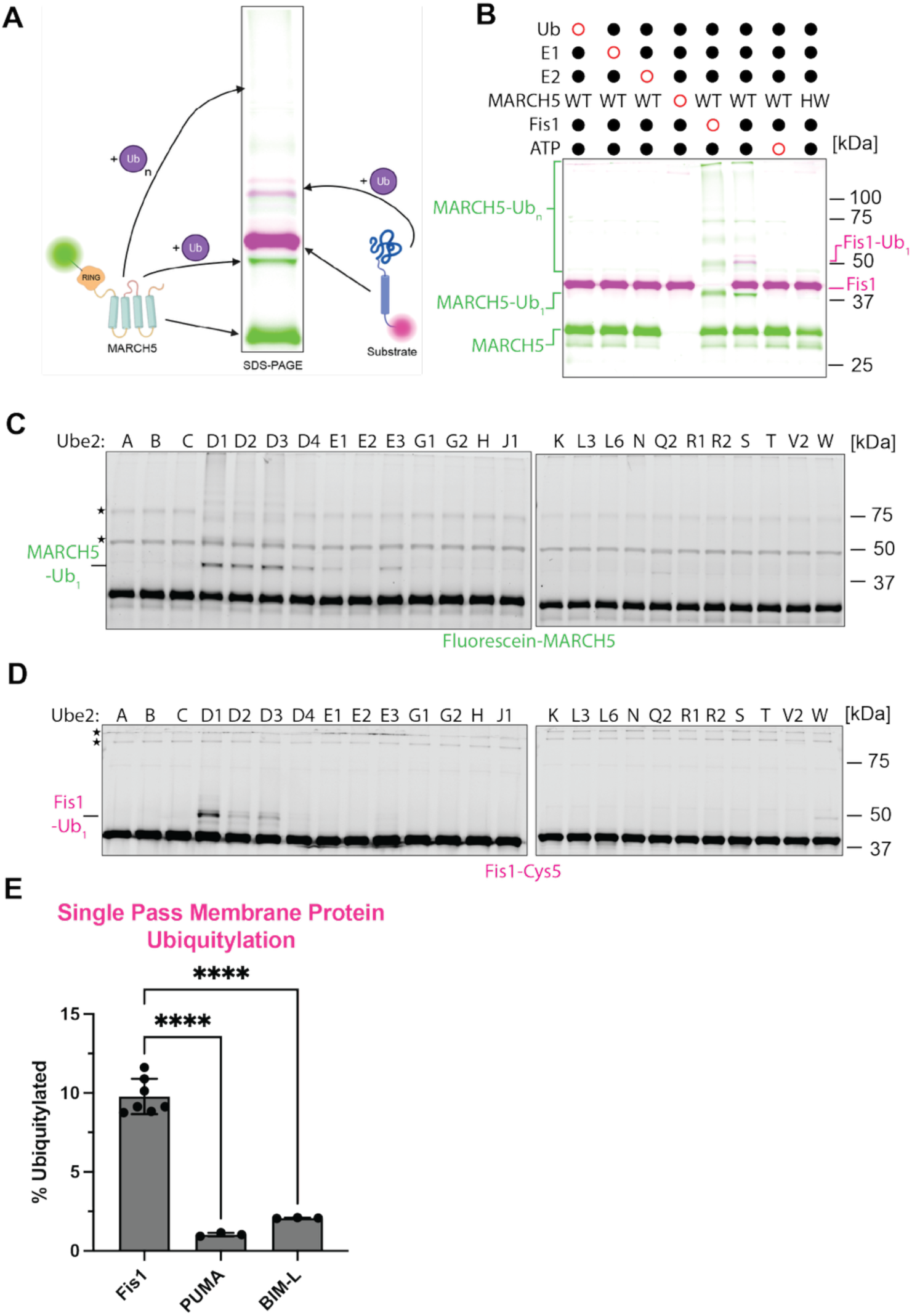
*In vitro* reconstitution of MARCH5 ubiquitylation activity. A) Diagram of dual labeled ubiquitylation assay. Sortase is used to attach a fluorescein-labeled LPXTG peptide to the N-terminus of MARCH5 or a Cy5-labeled GGGG peptide to the C-terminus of Fis1. Samples are run on polyacrylamide gels, which are subsequently scanned at 493 nm and 646 nm, to monitor the fluorescein and Cy5 channels, respectively. Higher molecular weight species are indicative of ubiquitylation. B) Representative gel demonstrates that substrate ubiquitylation (magenta) and auto-ubiquitylation (green) depend on E1, E2, ubiquitin, ATP, and catalytically active MARCH5. H43W (HW) is a catalytically dead variant of MARCH5. Image is false colored overlay of scans in fluorescein and Cy5 channels. Original images are shown in Figure S3A and S3B. The E2 enzyme Ube2D2 was used. C) Screen to identify E2 enzymes that facilitate MARCH5 auto-ubiquitylation imaged in the fluorescein channel. Non-specific bands labeled with a black star. 0.5 μM of each E2 enzyme was mixed with 0.5 μM MARCH5 and 5 μM Fis1 and reaction was run at 37° C for 60 minutes. D) Screen to identify E2 enzymes that facilitate Fis1-ubiquitylation. Same gels as in panel C, but imaged in the Cy5 channel to visualize Fis1. E) MARCH5 shows physiological substrate selectivity. 0.5 μM MARCH5 was mixed with 5 μM of each substrate candidate and the reaction was quenched at 20 minutes. The endogenous substrate Fis1 shows the highest level of ubiquitylation. All substrates had the format of FLAG_3x_-SUMO-Substrate-LPXTG. One-way ANOVA with Dunnett’s post hoc test, **** P < 0.0001.

Ubiquitylation activity was initially reconstituted in DDM by mixing MARCH5, Fis1, Ube1, Ube2D2, ubiquitin, ATP, and an ATP regeneration mix. After 20 minutes at 37° C, the reaction was quenched by mixing with 4x SDS PAGE Loading Buffer. Ubiquitylation activity was measured by running samples on SDS PAGE, visualizing the gels in the fluorescein and Cy5 channels, and quantifying the formation of higher molecular weight bands **(Figure S3A & B)**. Control reactions showed that ubiquitylation only occurs when E1, E2, ubiquitin, ATP and WT MARCH5 were all present **(Figure 2B)**. We observed no activity with the catalytically inactive H43W MARCH5 variant. As an orthogonal approach, we also followed the reactions by western blots against MARCH5, Fis1, and ubiquitin and observed the same results **(Figures S3C-E)**.

We next performed a time course assay and observed that both auto-ubiquitylation and Fis1 ubiquitylation display standard hyperbolic kinetics traces **(Figure S3F)**. We chose the 20-minute timepoint for our endpoint assays because this produced robust signal for easy quantification while still being close to the reaction midpoint.

Our initial reconstitution used the promiscuous E2 enzyme Ube2D2. We next sought to identify the optimal E2 enzyme for auto-ubiquitylation and Fis1 ubiquitylation. We performed an initial activity screen with 25 different E2 enzymes **(Figure 2C & D)**. We observed auto-ubiquitylation with the following Ube2 enzymes: D1, D2, D3, D4, E1, E3, and Q2. We observed Fis1 ubiquitylation with the following Ube2 enzymes: D1, D2, D3, and W. Interestingly, Ube2D1, Ube2D2, Ube2D3, Ube2E1, Ube2E3, and Ube2W had been previously shown to have functional or physical interaction with MARCH5^21,32–34^. We followed up our initial screen with more detailed analysis of the top hits. In this reaction, Ube2D2 reproducibly had the highest levels of substrate and auto-ubiquitylation **(Figure S3G-H)**. We therefore chose to use Ube2D2 as the E2 enzyme for all future assays.

To test the substrate selectivity of our reconstituted system, we repeated the ubiquitylation assay with the OMM tail-anchored proteins PUMA and BIM. Previous cellular studies with MARCH5 knocked out or knocked down showed no change in PUMA and BIM levels, suggesting that they are not MARCH5 substrates^23–27,35^. Similar to Fis1, these constructs had an N-terminal FLAG_3x_-SUMO tag for solubility and a C-terminal LPXTG motif for sortase labeling. Fis1 was robustly ubiquitylated whereas PUMA and BIM showed little ubiquitylation activity **(Figure 2E)**. Thus, our reconstituted system provides a rapid and quantitative readout of MARCH5 activity, recapitulating both auto-ubiquitylation and selective ubiquitylation of physiological, full-length membrane protein substrates.

### MARCH5 auto-ubiquitylation is necessary for activity

We next sought to use our cryo-EM structure and reconstituted system to probe the significance of key features within MARCH5. First, we examined the significance of the auto-ubiquitylation sites^36^. Lysine residues 40, 54, 257, and 268 had been previously identified as potential sites of ubiquitylation^37–40^. Structural analysis shows that residues K40, K54, and K268 are part of the RING domain or CTE and solvent exposed. Conversely, K257 is at the top of TM4, close to where the lipid headgroups are expected to be in the membrane **(Figure 3A)**. K257 is part of the positively charged patch we observed on the cytosolic face of MARCH5 **(Figure 3B)**.

**Figure 3:**
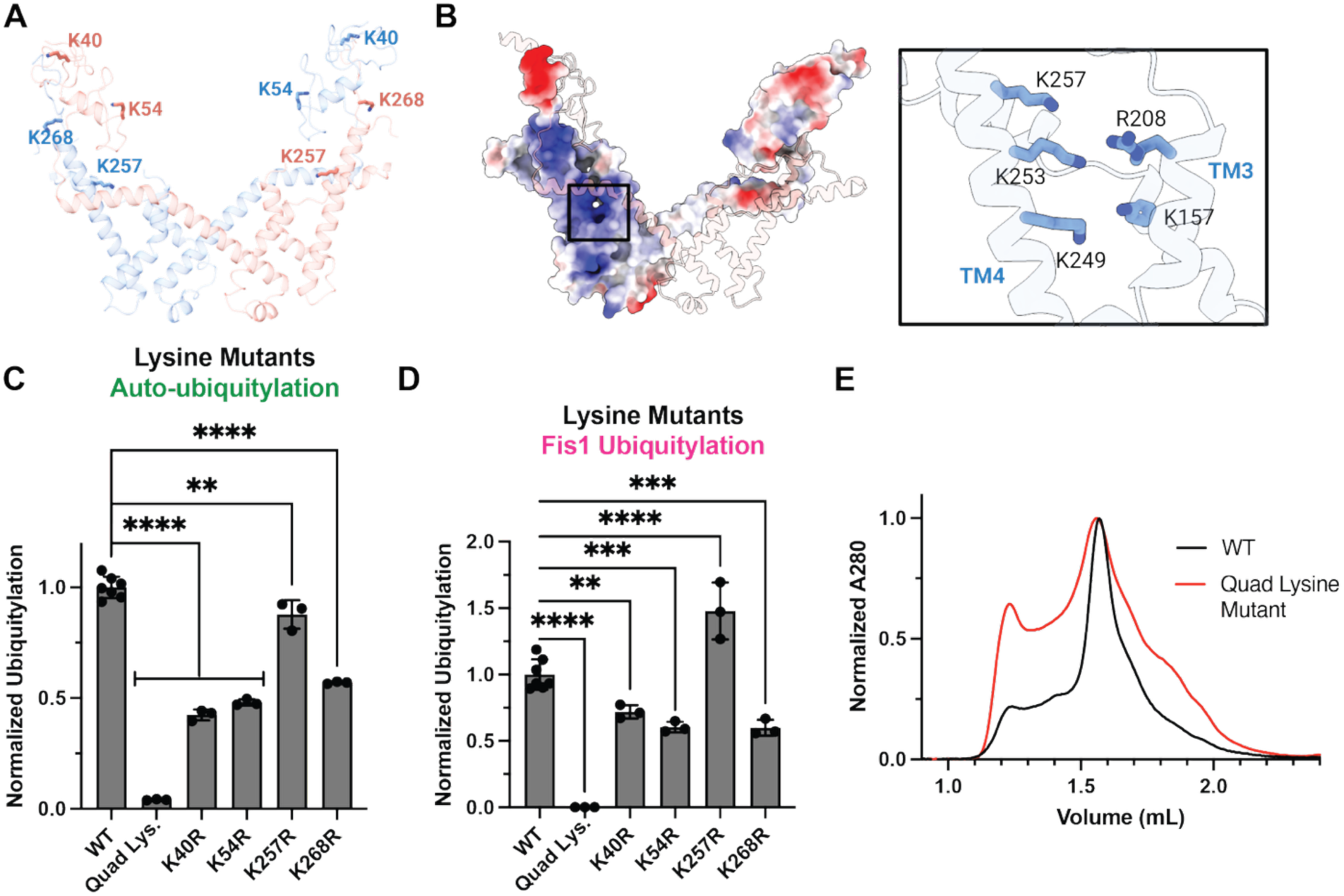
MARCH5 auto-ubiquitylation is necessary for activity. A) Previously annotated MARCH5 ubiquitylation sites are shown as sticks on the cryo-EM structure. The two protomers are colored as in Figure 1. B) Cryo-EM structure of MARCH5 colored by electrostatics shows a positively charged pocket close to the amphipathic helix. The pocket is composed of residues K157, R208, K249, K253, and K257. C) Quantification of MARCH5 auto-ubiquitylation. Error bars are standard deviation from 3 separate experiments. One-way ANOVA with Dunnett’s post hoc test, **** P < 0.0001, ** P < 0.01. D) Quantification of Fis1 ubiquitylation. Error bars are standard deviation from 3 separate experiments. One-way ANOVA with Dunnett’s post hoc test, **** P < 0.0001, *** P < 0.001, ** P < 0.01. E) Size exclusion chromatography shows that the main peak for the Quad Lysine Mutant overlaps with the main peak for WT MARCH5. 50 μL of 5 μM sample was injected into an S200 Increase 3.2/300 GL column. A280 was normalized so that maximum absorbance had a value of 1.0.

To test if these Lysine residues are auto-ubiquitylation sites, we mutated each residue to Arginine individually. Additionally, we mutated all four at once to generate the Quad Lysine Mutant. Functional analysis shows that the K40R, K54R, and K268R mutants each had an ∼50% drop in auto-ubiquitylation activity **(Figure 3C)**. The K257R mutant displayed a smaller, but still significant drop in auto-ubiquitylation activity, consistent with reduced solvent exposure of this position. The Quad lysine mutant had minimal auto-ubiquitylation activity.

Fis1 ubiquitylation largely followed the same trends of auto-ubiquitylation. The K40R, K54R, and K268R mutations each led to a ∼50% drop in ubiquitylation activity **(Figure 3D)**. The K257R construct displayed increased Fis1 ubiquitylation despite a modest drop in auto-ubiquitylation. Interestingly, the Quad Lysine Mutant did not facilitate Fis1 ubiquitylation. To test if the Quad Lysine Mutant led to a defect in MARCH5 folding or oligomerization, we performed size exclusion chromatography. We observed modest broadening of the peak compared to WT MARCH5, but no shift in the main peak location, indicating that the protein is still a dimer and there is no gross folding defect **(Figure 3E)**. We conclude that MARCH5 auto-ubiquitylates at multiple residues and that the lysine residues are required for MARCH5 activity.

### The conserved amphipathic helix is important for MARCH5 activity

Another defining feature of the MARCH5 structure is the amphipathic helix between the RING domain and TM1 **(Figure 4A)**. The amphipathic nature of the helix is well conserved **(Figure 4B)**. To probe the functional significance of the amphipathic helix, we generated the V82D, V85D, A89D, I93D mutant, which mutates four residues on the hydrophobic face of the amphipathic helix to destroy the amphipathic character. We refer to this as Quad Aspartate Mutant. This mutant had a low, but detectable level of auto-ubiquitylation **(Figure 4C)**, but no detectable substrate ubiquitylation **(Figure 4D)**.

**Figure 4:**
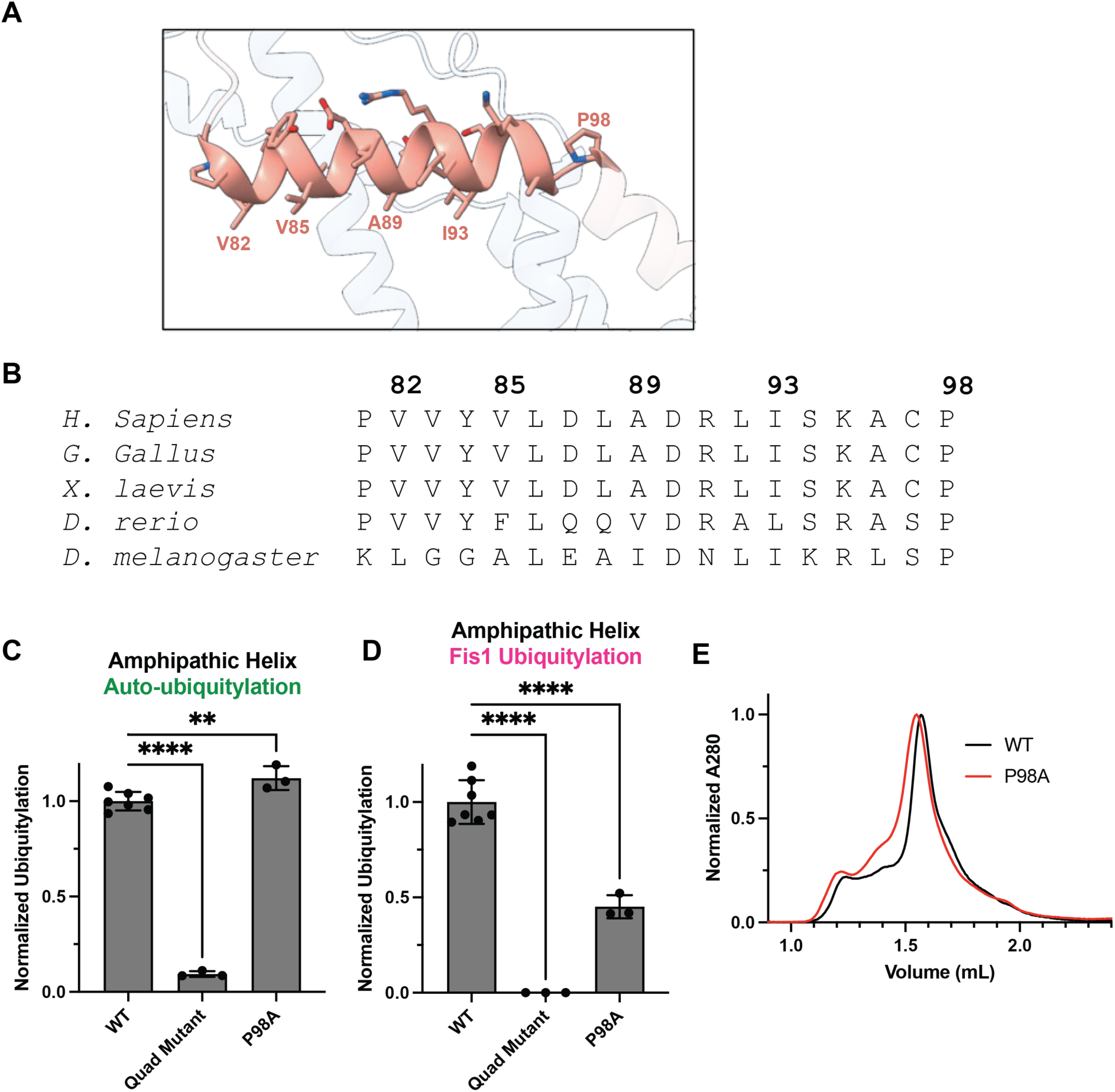
Analysis of amphipathic helix. A) Cryo-EM structure of MARCH5 showing the amphipathic helix. Proline 98 and residues mutated in the Quad Aspartate Mutant are shown as sticks. Protomer coloring is the same as Figure 1. B) Sequence alignment shows conservation of amphipathic helix and proline kink. C) Quantification of MARCH5 auto-ubiquitylation. Error bars are standard deviation from 3 separate experiments. One-way ANOVA with Dunnett’s post hoc test, **** P < 0.0001, ** P < 0.01. D) Quantification of Fis1 ubiquitylation. Error bars are standard deviation from 3 separate experiments. One-way ANOVA with Dunnett’s post hoc test, **** P < 0.0001. E) Size exclusion chromatography show that the main peak for the P98A mutant overlaps with the main peak for WT MARCH5. 50 μL of 5 μM sample was injected into an S200 Increase 3.2/300 GL column. A280 was normalized so that maximum absorbance had a value of 1.0.

We next probed the role of P98, which forms a kink between the amphipathic helix and TM1 and is strictly conserved **(Figure 4B)**. The P98A mutation showed a modest increase in auto-ubiquitylation activity **(Figure 4C)**, but a 50% drop in Fis1 ubiquitylation, providing a separation of function mutant **(Figure 4D)**. Size exclusion chromatography showed nearly identical peak shapes between WT MARCH5 and P98A, indicating no defects in folding or oligomerization **(Figure 4E)**.

### A conserved CTE-RING interaction is essential for MARCH5 activity

The cryo-EM structure of the MARCH5 homodimer shows that the CTE of protomer 1 docks onto the RING domain of protomer 2 **(Figure 5A)**. However, the RING domain was one of the least resolved regions within the structure with a local resolution of 5.5 Å **(Figure S2C)**. We therefore sought to solve the structure of the RING-CTE complex by X-ray crystallography. To stabilize the RING-CTE interaction, we generated a fusion construct consisting of the MARCH5 RING domain, CTE, and the receiver domain from *Myxococcus xanthus* social motility protein FrzS as a crystallization scaffold **(Figure S4A)**. FrzS was chosen because it crystallizes at high resolution and has the N and C-termini positioned to allow for stable interaction between the CTE and RING domain^41^. The resulting construct formed crystals within 24 h at room temperature. We solved the crystal structure via molecular replacement with the FrzS domain with an overall resolution of 2.4 Å **(Table S1)**.

**Figure 5:**
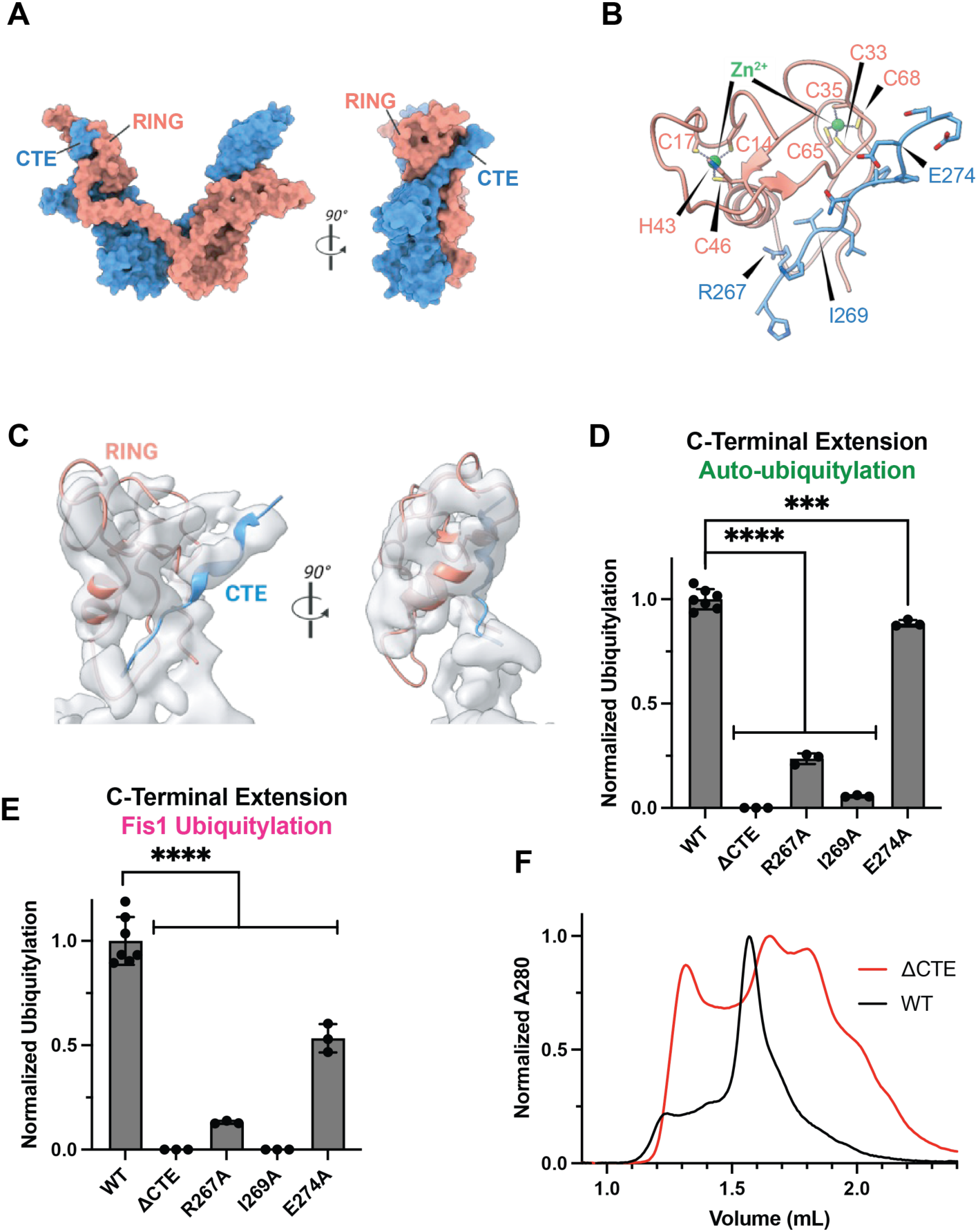
MARCH5 activity depends on CTE-RING domain contacts. A) Surface representation of MARCH5 homodimer cryo-EM structure showing how CTE of subunit A (salmon) docks onto the RING domain of subunit B (blue). B) Crystal structure of CTE-RING fusion construct showing important contacts between CTE and RING domain (PDB 40QX). FrzS domain omitted for clarity. C) The CTE-RING crystal structure docks well into cryo-EM density D) Quantification of MARCH5 auto-ubiquitylation. Error bars are standard deviation from 3 separate experiments. One-way ANOVA with Dunnett’s post hoc test, **** P < 0.0001, *** P < 0.001. E) Quantification of Fis1 ubiquitylation. Error bars are standard deviation from 3 separate experiments. One-way ANOVA with Dunnett’s post hoc test, **** P < 0.0001. F) SEC shows an oligomerization defect with ΔCTE mutant. 50 μL of 5 μM sample was injected into an S200 Increase 3.2/300 GL column. A280 was normalized so that maximum absorbance had a value of 1.0.

The resulting crystal structure shows tight packing of the CTE against the RING domain and the expected coordination of the critical Zn^2+^ ions **(Figure 5B)**. The FrzS domain is distant from the RING-CTE interface and does not appear to influence this interaction **(Figure S4B)**. Docking the RING-CTE structure into the Cryo-EM map of the MARCH5 homodimer shows general agreement between the two structures **(Figure 5C)**.

As previous studies with Doa10, the yeast homolog of human MARCH6, showed that truncation of the CTE almost completely abolished the degradation of Deg1 substates^42^, we hypothesized that the CTE-RING interaction was also important for MARCH5 activity. Structure analysis shows that R267, I269, and E274 in the CTE all form close contacts with the RING domain **(Figure 5B)**. Furthermore, multiple sequence alignment reveals strong conservation of the CTE **(Figure S4C)**. To test our hypothesis, we generated four different constructs: R267A, I269A, E274A, and ΔCTE, which deletes residues 267-278.

Consistent with our hypothesis, the ΔCTE construct had no activity for auto-ubiquitylation and Fis1 ubiquitylation **(Figure 5D & E)**. The R267A and I269A variants had severe (>75%) defects in both activities, but were not completely dead. Notably, these activity drops are more severe than the ∼50% drop with K268R ubiquitylation site mutation **(Figure 3)**, indicating that these mutations do more than simply disrupt ubiquitylation of K268. By contrast, the E274A mutant retained 80% of auto-ubiquitylation and 50% of Fis1 ubiquitylation, indicating that it plays a less critical role in MARCH5 activity.

We envisioned two models for how the CTE-RING interaction could contribute to MARCH5 activity. In the first model, the CTE allosterically activates the MARCH5 RING domain. In the second model, the CTE-RING interaction stabilizes the MARCH5 dimer, which is essential for ubiquitylation activity^36^. To help differentiate between these models, we asked if the ΔCTE construct could be rescued by adding the CTE peptide in trans. We synthesized a CTE peptide consisting of MARCH5 residues 267-278 and repeated our activity assays with ΔCTE MARCH5. Even in the presence of 100 μM CTE peptide, there was still no detectable auto-ubiquitylation **(Figure S4D)** or Fis1 ubiquitylation **(Figure S4E)**. NanoDSF experiments showed that the CTE peptide could bind to ΔCTE MARCH5 **(Figure S4F)**. To test if the ΔCTE construct has a defect in folding or oligomerization, we performed size exclusion chromatography. We observed a pronounced rightward shift with the ΔCTE construct, consistent with reduced dimer formation **(Figure 5F)**. We conclude that the CTE-RING interaction is critical for MARCH5 activity, likely via stabilization of the MARCH5 dimer.

### Complementation of MARCH5 KO cells confirms in vitro observations

We next sought to interrogate the functional impact of the structural motifs in a cellular context. To do so, we obtained a MARCH5 knockout (KO) HEK293 cell line which showed complete loss of MARCH5 expression via western blotting **(Figure S5A & B)**. Consistent with previous reports, we observed increased mitochondrial fragmentation in KO cells as visualized by MitoTracker staining and increased cell size **(Figures 6A & B)**^19,20,43–45^.

**Figure 6:**
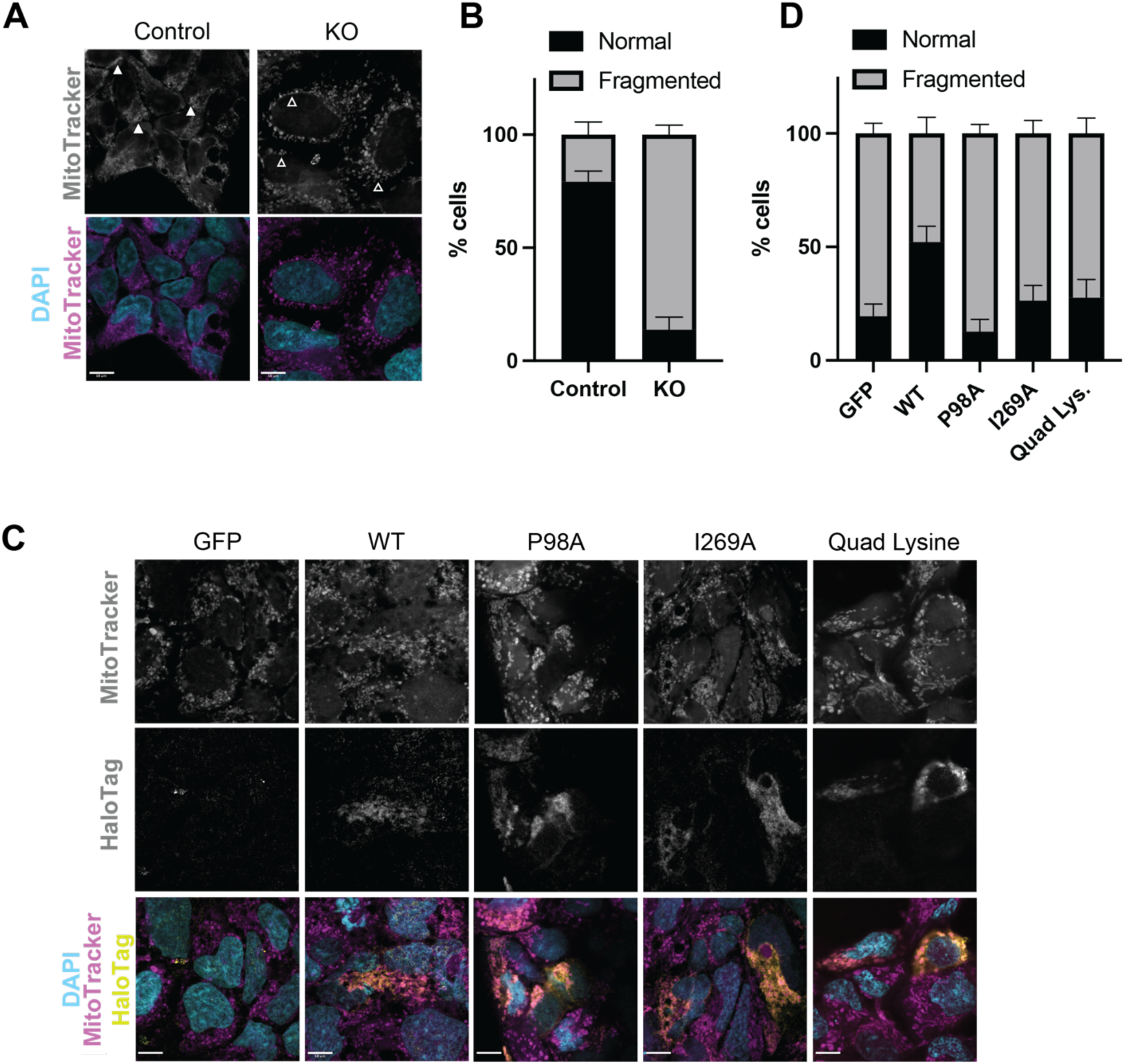
Complementation assay with MARCH5 KO cells. A) Deletion of MARCH5 leads to mitochondrial fragmentation. Confocal images showing mitochondrial morphology in control and MARCH5 KO HEK293 cells. Mitochondria are labeled with MitoTracker Red CMXRos (magenta) and nuclei are counterstained with DAPI (cyan). Scale bar is 10 μm. Solid white arrowheads point to examples of normal mitochondria and open white arrowheads point to fragmented mitochondria. B) Quantification of mitochondrial defects in control (n=231) and KO (n=190) cells from panel A. Bars show the percentage of cells with normal or fragmented mitochondria; error bars indicate the 95% Wilson-Brown confidence interval with n>150 cells per conditions from two independent experiments. C) Deletion of MARCH5 leads to mitochondrial fragmentation which is rescued by expression of WT MARCH5. Representative confocal images of MARCH5 KO cells complemented with WT HaloTag-MARCH5 or the indicated mutants. Mitochondria were labeled with MitoTracker Red CMXRos (magenta). HaloTag-MARCH5 was visualized by Janelia Fluor 646 (yellow). Nuclei were counterstained with DAPI (cyan). KO cells were transfected with GFP as a control (GFP channel not shown). D) Quantification of transfected cells shown in panel C. Bars show the percentage of cells with normal or fragmented mitochondria; error bars indicate the 95% Wilson-Brown confidence interval with n>110 cells per condition from two independent experiments (GFP: n=242; WT: n=188; P98A: n=190; I269A: n=186; Quad Lysine: n=134).

To restore expression of MARCH5 in KO cells, we generated HaloTag-MARCH5 constructs with varying promotor strengths^46^. We tested the expression levels of these constructs in KO and control cells via western blotting and selected the one that had expression levels most similar to endogenous MARCH5 in WT HEK293T cells **(Figure S5A)**. Interestingly, expression of HaloTag-MARCH5 was consistently higher in KO cells than control cells with endogenous MARCH5 **(Figure S5A & B)**, consistent with previous reports that MARCH5 expression is regulated by auto-ubiquitylation and degradation^19,36^. WT control cells transfected with WT HaloTag-MARCH5 showed robust labeling with the HaloTag ligand Janelia Fluor 646 and co-localization with MitoTracker **(Figure S5C)**, indicating that the exogenously expressed protein was targeted correctly. Importantly, control cells expressing exogenous WT HaloTag-MARCH5 did not exhibit any notable changes in their mitochondrial morphology **(Figure S5C)**.

We next asked whether restoring MARCH5 expression could rescue the mitochondrial fragmentation phenotype in KO cells. We generated the P98A, I269A, and Quad Lysine mutants in the expression-optimized MARCH5 construct. Western blotting analysis of control and KO cells expressing these MARCH5 variants showed increased accumulation of all MARCH5 variants that were inactive in our *in vitro* assays **(Figure S5B)**, consistent with MARCH5 auto-ubiquitylation playing an important role in regulation of MARCH5 expression levels^19,36^. We then scored transfected cells for mitochondrial morphology. As expected, KO cells transfected with WT HaloTag-MARCH5 showed a substantial increase in the percentage of cells with normal mitochondrial morphology compared to our negative control of KO cells transfected with GFP **(Figure 6C & D)**. Conversely, the P98A, I269A, and Quad Lysine mutants all showed reduced rescue. All variants, including the wildtype HaloTag-MARCH5, co-localized with MitoTracker, indicating that the protein was targeted properly **(Figure 6C)**. We conclude that the complementation experiments largely match the results of our *in vitro* analysis.

## Discussion

Here we report the first structure of a metazoan MARCH family E3 ligase, a 4.1 Å cryo-EM structure of full-length MARCH5 that reveals a homodimer. We pair this with a 2.4 Å crystal structure of the RING-CTE interface and *in vitro* reconstitution of MARCH5 activity with a full-length membrane protein substrate. Together, these data provide a structural and biochemical foundation for a mitochondrial E3 ligase that regulates mitochondrial dynamics and apoptosis and is a candidate cancer target.

Our central finding is that the CTE-RING interaction is essential for MARCH5 activity. In the dimer, the CTE of one protomer docks onto the RING domain of the other, and the crystal structure resolves this interface at high resolution. Mutating contact residues or deleting the CTE severely reduced both auto-ubiquitylation and Fis1 ubiquitylation, and the ΔCTE protein showed an altered size exclusion profile. Because a CTE peptide added in trans bound ΔCTE MARCH5 but failed to restore activity, we favor a model in which the CTE-RING contact stabilizes the dimer. An additional allosteric role cannot be excluded and will be an interesting subject for future work.

The RING-CTE interaction may be a general feature of MARCH family E3 ligases. Recent structure-function studies with Doa10, the yeast homolog of MARCH6, show that CTE-RING contacts are also essential for ubiquitylation activity^10,11^. Because Doa10 is a monomeric, 14-helix protein, its equivalent interaction must occur within a single chain, whereas MARCH5 positions it across a dimer interface. Whether other MARCH ligases use similar arrangements is an open question that our structures now make addressable.

Our work opens several avenues for future study. While our reconstitution was performed in detergent, the system displays physiological substrate selectivity, robustly ubiquitylating Fis1 but showing minimal activity with PUMA or BIM. Furthermore, the effects of our mutations *in vitro* are largely mirrored in complementation assays in MARCH5 knockout cells. These observations support the physiological relevance of our system and make it a platform for incorporating lipids, which will reveal how the bilayer shapes MARCH5 organization and catalysis. Future avenues of investigation should prioritize understanding how MARCH5 interacts with other proteins in the OMM, including substrates. Adding such partners should clarify how MARCH5 is regulated and how it recognizes its targets. The P98A mutant, which alters the kink between the amphipathic helix and TM1, partially separates auto-ubiquitylation from Fis1 ubiquitylation and may provide an entry point for dissecting substrate binding specificity. Finally, the role of auto-ubiquitylation is unresolved. The Quadruple Lysine Mutant lost both auto-ubiquitylation and substrate ubiquitylation, so it remains to be determined whether MARCH5 activity is regulated by its own modification. Defining the ubiquitin chain architecture and the timing of these modifications will help distinguish these possibilities.

Our structures also provide a template for therapeutic development. Disrupting the CTE-RING interface or the dimer could provide a route to selective MARCH5 inhibition, which may be especially relevant in tumors with ATAD1 and PTEN co-deletion, where MARCH5 loss is synthetically lethal^16^. More broadly, our work establishes a framework for dissecting how membrane-embedded E3 ligases are organized and regulated.

## Materials and Methods

**Table 1:** Key reagents.

| **Antibodies** | **Catalog number** | **Source** | **RRID** |
|---|---|---|---|
| Rabbit anti-FLAG | F7425 | Sigma | AB_439687 |
| Mouse anti-ubiquitin | sc-8017 | Santa Cruz | AB_ 628423 |
| Rabbit anti-MARCH5 | MA5-57967 | Invitrogen | AB_ 3680989 |
| Mouse anti-β-actin | MA1-140 | Invitrogen | AB_ 2536844 |
| Goat anti-mouse secondary | 31430 | Invitrogen | AB_228307 |
| Goat anti-Rabbit secondary | SA00001-2 | Proteintech | AB_2722564 |
| **Reagent** |  |  |  |
| Isopropyl β-D-1-thiogalactopyranoside (IPTG) | V3951 | Promega |  |
| Lysozyme | J60701-14 | Thermo |  |
| Phenylmethylsulfonyl fluoride (PMSF) | P20270 | RPI Corp |  |
| Universal nuclease | 88702 | Pierce |  |
| Ni-NTA resin | 30250 | Qiagen |  |
| Amylose resin | E8021S | New England Biolabs |  |
| n-Dodecyl β-D-maltoside (DDM) | 69227-93-6 | GoldBio |  |
| E2 screening kit | J1100 | UBPBio |  |
| Recombinant human ubiquitin | U-100H | R&D Systems |  |
| GST-Ube1 | E-306 | R&D Systems |  |
| UbcH5a/UBE2D1 | E2-616 | R&D Systems |  |
| UbcH5b/UBE2D2 | E2-622 | R&D Systems |  |
| UbcH5c/UBE2D3 | E2-627 | R&D Systems |  |
| Creatine phosphate | AC337340010 | Thermo |  |
| ATP | J60336-14 | Thermo |  |
| CTE peptide (RKILNYPEQEEA) | Custom | GenScript |  |
| Fluorescein-SLPSTG peptide | Custom | GenScript |  |
| GGGGK-Cy5 peptide | Custom | GenScript |  |
| SuperSignal West Femto Maximum Sensitivity Substrate | 34095 | Thermo |  |
| LumiTracker® Mito Red CMXRos | 2251 | Lumiprobe |  |
| Janelia Fluor 646 HaloTag Ligand | GA1120 | Promega |  |
| **Cell lines** |  |  |  |
| MARCH5 KO HEK293 Cells | EDC90553 | EDITGENE |  |
| WT HEK 293 Cells |  | EDITGENE |  |

### Plasmids

**Table 2:** Plasmid used in this study.

| **Bacterial expression** |  |  |
| **Plasmid** | **Description** | **Reference** |
|---|---|---|
| p681_MLW | His<sub>10</sub>-bdNEDD8-RING-FrzS-CTE (crystal construct) | This study |
| p549_MLW | His<sub>6</sub>-thrombin-MBP-TEV-MARCH5 (cryo-EM construct) | This study |
| p085_BA | His<sub>10</sub>-MBP-TEV-GGGS-MARCH5(WT) | This study |
| p086_BA | His<sub>10</sub>-MBP-TEV-GGGS-MARCH5(ΔCTE) | This study |
| p092_BA | His<sub>10</sub>-MBP-TEV-GGGS-MARCH5(K40/54/257/268R) | This study |
| p093_BA | His<sub>10</sub>-MBP-TEV-GGGS-MARCH5(V82/V85/A89/I93D) | This study |
| p094_BA | His<sub>10</sub>-MBP-TEV-GGGS-MARCH5(H43W) | This study |
| p095_BA | His<sub>10</sub>-MBP-TEV-GGGS-MARCH5(K40R) | This study |
| p096_BA | His<sub>10</sub>-MBP-TEV-GGGS-MARCH5(K54R) | This study |
| p097_BA | His<sub>10</sub>-MBP-TEV-GGGS-MARCH5(K257R) | This study |
| p098_BA | His<sub>10</sub>-MBP-TEV-GGGS-MARCH5(K268R) | This study |
| p099_BA | His<sub>10</sub>-MBP-TEV-GGGS-MARCH5(R267A) | This study |
| p100_BA | His<sub>10</sub>-MBP-TEV-GGGS-MARCH5(I269A) | This study |
| p101_BA | His<sub>10</sub>-MBP-TEV-GGGS-MARCH5(E274A) | This study |
| p102_BA | His<sub>10</sub>-MBP-TEV-GGGS-MARCH5(P98A) | This study |
| p089_BA | His<sub>10</sub>-3C-3XFLAG-SUMO-Fis1-LPSTG | This study |
| p125_BA | His<sub>10</sub>-3C-3XFLAG-SUMO-thrombin-PUMA-LPSTG | This study |
| p126_BA | His<sub>10</sub>-3C-3XFLAG-SUMO-thrombin-BimL-LPSTG | This study |
| **Mammalian expression** |  |  |
| **Plasmid** | **Description** | **Reference** |
| p110_BA | HaloTag-MARCH5(WT) under pUdOm1.1 promoter | This study |
| p111_BA | HaloTag-MARCH5(WT) under pUdOm1.2 promoter | This study |
| p112_BA | HaloTag-MARCH5(WT) under pUdOm1.3 promoter | This study |
| p113_BA | HaloTag-MARCH5(WT) under pUdOm1.4 promoter | This study |
| p114_BA | HaloTag-MARCH5(WT) under pUdOm1.5 promoter | This study |
| p118_BA | HaloTag-MARCH5(H43W) under pUdOm1.3 promoter | This study |
| p119_BA | HaloTag-MARCH5(P98A) under pUdOm1.3 promoter | This study |
| p120_BA | HaloTag-MARCH5(I269A) under pUdOm1.3 promoter | This study |
| p121_BA | HaloTag-MARCH5(K40/54/257/268R) under pUdOm1.3 promoter | This study |

The cryo-EM construct was cloned into a pET28b vector with N-terminal His_6_ tag followed by a maltose-binding protein (MBP) solubility domain, followed by full-length *H. sapiens* MARCH5. The MARCH5 construct for *in vitro* assays was created by cloning full-length *H. sapiens* MARCH5 into a pET28b vector with N-terminal His_10_-MBP-TEV-GGGS to facilitate N-terminal tag cleavage and sortase labeling^47^. MARCH5 variants were created by cloning a different insert into that same pET28b vector or using QuikChange mutagenesis.

Fis1, PUMA, and BIM were cloned into a pET28b vector with N-terminal His_10_ tag followed by a 3C protease site and C-terminal LPSTG to facilitate N-terminal tag cleavage and C-terminal sortase labeling. The insert consisted of 3xFLAG-SUMO followed by the full-length protein of interest, a construct design used before for tail-anchored protein purification^48–50^.

The crystallization construct was cloned into a pET28b vector with N-terminal His_10_ tag followed by a bdNEDD8 solubility domain^47^. The fusion construct consisted of the RING domain from *H. sapiens* MARCH5 (residues 12-76) followed by the receiver domain of *M. xanthus* FrzS (residues 3-124) and the *H. sapiens* MARCH5 CTE (residues 266-278).

Constructs for mammalian expression were gene synthesized (Twist Bioscience) and cloned into a pUdOm1 vector. The insert consisted of N-terminal HaloTag followed by full-length WT MARCH5 or MARCH5 containing the indicated mutation(s).

### Expression, purification, and sortase labeling of MARCH5 for *in vitro* studies

WT MARCH5 and MARCH5 variants with N-terminal His_10_-MBP-TEV-GGGS tag for use in *in vitro* assays were expressed in LOBSTR-BL21(DE3) *E. coli* with the pRIL plasmid (Agilent). Cells were grown in terrific broth at 37°C until OD_600_ = 0.6-0.7. Protein expression was induced by addition of 0.25 mM isopropyl β-D-1-thiogalactopyranoside (IPTG, RPI Corp). Upon induction, temperature was dropped to 20°C and cells were incubated for 3 h. Cells were pelleted by centrifuging for 20’ at 3000 x g. The cell pellet from 2 L of culture was resuspended in 40 mL of MARCH5 Lysis buffer (50 mM HEPES pH 7.5, 300 mM NaCl, 25 mM imidazole, 0.01 mM EDTA, 1 mM DTT, 10% glycerol, 0.05% n-dodecyl-β-D-maltoside (DDM)) supplemented with 0.05 mg/mL lysozyme (Thermo) and 1 mM Phenylmethylsulfonyl fluoride (PMSF). Resuspended pellets were stored at -80° C until purification.

Cell pellets were thawed in water and then kept on ice throughout the procedure to minimize proteolysis. After thawing, 2 μL of Universal Nuclease (Pierce) was added to the cell pellet and then incubated for 30’. Volume was brought to 50 mL by addition of MARCH5 Lysis Buffer, then cells were transferred to a metal cup surrounded by ice and lysed by sonication. Cell debris was pelleted by centrifugation at 7000 x g for 30’. Cell membranes were then pelleted by centrifuging the supernatant at 302,000 x g for 1 h. The membrane pellet was then gently resuspended in MARCH5 Lysis buffer containing 1% DDM and resolubilized for 1 h.

Insoluble material was pelleted by centrifuging for 30’ at 38,758 x g. The supernatant was then incubated with Ni-NTA resin previously equilibrated in MARCH5 Lysis buffer for 20’. The sample was then loaded onto a gravity column for purification by Ni-NTA affinity chromatography (Qiagen). 2 µL Universal Nuclease (Pierce) was added to reduce column clogging. Ni-NTA resin was washed with 15 column volumes (CV) of MARCH5 Lysis buffer, followed by 10 CV MARCH5 Wash Buffer (50 mM HEPES pH 7.5, 150 mM NaCl, 50 mM imidazole, 0.01 mM EDTA, 1 mM DTT, 10% glycerol, 0.05% DDM).

Sample was eluted with 2.5 CV MARCH5 Elution Buffer (50 mM HEPES pH 7.5, 150 mM NaCl, 250 mM imidazole, 0.01 mM EDTA, 1 mM DTT, 10% glycerol, 0.05% DDM) and concentrated to 2 mL in a 100 kDa MWCO Pierce Ultra centrifugal filter (Thermo). Protein concentration was determined by Bradford assay. Sample was mixed with 1:10 TEV protease, 1:10 sortase, 20:1 fluorescein-SLPSTG, and 2 mM DTT in Sortase Reaction buffer (50 mM Tris pH 7.4, 150 mM NaCl, 10 mM CaCl_2_, 0.05% DDM) in a total volume of 4.5 mL and incubated for 14h at 4° to cleave the N-terminal His_10_-MBP tag and replace it with a fluorescein-labeled peptide. This and all subsequent steps were protected from light in addition to keeping on ice.

Following tag cleavage and sortase labeling, His_10_-MBP was removed by passing over 0.6 mL amylose resin (New England Biolabs) previously equilibrated in MARCH5 Wash buffer, then washing the resin with 2 mL MARCH5 Wash buffer and collecting all flow-through. The cleared sample and washes were then concentrated to < 1 mL in a 100 kDa MWCO Pierce Ultra centrifugal filter (Thermo). Aggregates were removed by pelleting at 21,130 x g for 10’. The protein was further purified by size exclusion chromatography (SEC) on a Superdex 200 Increase 10/300 GL column (GE Healthcare) in MARCH5 FPLC Buffer (20 mM Tris-HCl pH 7.5, 100 mM NaCl, 1 mM DTT, 0.05% DDM). Peak fractions were pooled, concentrated to ∼1 mg/mL in a 100 kDa MWCO Pierce Ultra centrifugal filter (Thermo) and aliquots were flash-frozen in liquid nitrogen and stored at -80°C. Protein concentrations were determined by Bradford assay.

### Expression, purification, and sortase labeling of single pass membrane proteins

Full-length human Fis1, PUMA, and BimL bearing an N-terminal His_10_-3C-3XFLAG-SUMO tag and C-terminal LPSTG tag were expressed in E. coli LOBSTR-BL21(DE3) cells grown in Terrific Broth at 37°C. When the cultures reached an OD_600_ of 0.6-0.7, expression was induced with 0.25 mM isopropyl β-D-1-thiogalactopyranoside (IPTG). After 18 h at 16°C, cells were harvested by centrifugation at 3,000 g for 20 min. The cell pellet from 2 L of culture was resuspended in 45 mL of MARCH5 Lysis buffer supplemented with 0.05 mg/mL lysozyme (Sigma) and 1 mM Phenylmethylsulfonyl fluoride (PMSF). Resuspended pellets were stored at -80° C until purification.

Cells were thawed and lysed by sonication as described for MARCH5 and lysate was incubated for 1 h in MARCH5 Lysis buffer containing 1% DDM. Insoluble material was pelleted by centrifuging for 1 h at 38,758 x g. The supernatant was then incubated with Ni-NTA resin for 20’. Resin was collected on a gravity column, and 2 µL Universal Nuclease (Pierce) was added to reduce column clogging. The resin was washed with 10 CV MARCH5 Lysis buffer supplemented with an additional 200 mM NaCl, followed by 10 CV MARCH5 Lysis buffer and 10 CV MARCH5 Wash buffer.

Sample was eluted using 3 CV MARCH5 Elution buffer and concentrated to 2 mL in a 50 kDa MWCO Amicon Ultra centrifugal filter (Millipore). Protein concentration was determined by Bradford assay. Sample was mixed with 1:20 3C protease, 1:10 sortase, 20:1 GGGGK-Cy5, and 2 mM DTT in Sortase Reaction buffer in a total volume of 4.5 mL and incubated overnight at 4° C to cleave the N-terminal His_10_ tag and add a C-terminal Cy5-labeled peptide. This and all subsequent steps were protected from light in addition to keeping on ice.

Following tag cleavage and sortase labeling, the sample was concentrated to < 1 mL in a 50 kDa MWCO Amicon Ultra centrifugal filter (Millipore). Aggregates were removed by pelleting at 21,130 x g for 10’. The protein was further purified by size exclusion chromatography (SEC) on a Superdex 200 Increase 10/300 GL column (GE Healthcare) in MARCH5 FPLC Buffer. Peak fractions were pooled, concentrated to ∼5 mg/mL in a 50 kDa MWCO Amicon Ultra centrifugal filter (Millipore) and aliquots were flash-frozen in liquid nitrogen and stored at -80° C. Protein concentrations were determined by A_280_ using a calculated extinction coefficient (Expasy).

### Expression and Purification of crystallization construct

The crystallization construct (p681_MLW) was expressed in BL21 DE3 cells with the pRIL plasmid (Agilent). Cells were grown in terrific broth at 37° C until OD_600_ = 0.6-0.8. Protein expression was induced by addition of 0.25 mM isopropyl β-D-1-thiogalactopyranoside (IPTG, RPI corp). Upon induction, temperature was dropped to 16° C and cells were incubated for 16 h. Cells were pelleted by centrifuging for 20’ at 3000 x g. The cell pellet from 2 L of culture was resuspended in 50 mL of Lysis Buffer (50 mM Tris pH 7.5, 100 mM Potassium Acetate, 20 mM Imidazole, 0.01 mM EDTA, 2 mM DTT), supplemented with 0.05 mg/mL lysozyme (Simga) and 1 mM Phenylmethylsulfonyl fluoride (PMSF). Samples were stored at -80° C until purification.

Cell pellets were thawed in water and then kept on ice throughout the procedure to minimize proteolysis. After thawing, 2 μL of Universal Nuclease (Pierce) was added to each cell pellet and volume was brought to ∼120 mL by addition of Lysis Buffer. Cells were transferred to a metal cup surrounded by ice and lysed by sonication. The supernatant was isolated by centrifugation at 18,500 x g for 30’ at 4° C and purified by Ni-NTA affinity chromatography (Thermo Fisher) on a gravity column. Ni-NTA resin was washed with 30 column volumes (CV) of Lysis Buffer. Sample was eluted with 6 CV of Elution Buffer (20 mM Tris pH 7.5, 150 mM NaCl, 250 mM Imidazole, 0.01 mM EDTA, 1 mM DTT). The His_10_-NEDD8 tag was cleaved by addition of 250 μg of NEDP1 protease and incubation at 4° C for 3 h with gentle agitation.

Following tag cleavage, the sample was concentrated to < 1 mL in a 10 kDa MWCO Amicon Ultra centrifugal filter (Millipore). The protein was further purified by size exclusion chromatography (SEC) on a Enrich SEC70 10x 300 column (Bio-Rad) in FPLC Buffer (50 mM Tris pH 7.5, 150 mM NaCl, 2 mM DTT). Peak fractions were pooled, concentrated to 19 mg/mL in a 10 kDa MWCO Amicon Ultra centrifugal filter (Millipore) and aliquots were flash-frozen in liquid nitrogen and stored at -80° C. Protein concentrations were determined by A_280_ using a calculated extinction coefficient (Expasy).

### Expression and Purification of MARCH5 for cryo-EM

Full-length human MARCH5 bearing an N-terminal His_6_-MBP tag was expressed in *E. coli* LOBSTR-BL21(DE3) cells grown in Terrific Broth. When the cultures reached an OD_600_ of 1.0, expression was induced with 1 mM isopropyl β-D-1-thiogalactopyranoside (IPTG). After 18 h at 16 °C, cells were harvested by centrifugation at 4,000 g for 20 min.

Cells were lysed by sonication, and unbroken cells and debris were removed by centrifugation at 4,000 g for 30’. Membranes were pelleted from the resulting supernatant by ultracentrifugation at 100,000 g for 1 h and solubilized for 1 h in buffer containing 50 mM HEPES, 300 mM NaCl, 1 mM DTT, 10% glycerol, 10 mM imidazole, and 1% n-dodecyl-β-D-maltoside (DDM). Insoluble material was removed by centrifugation at 30,000 g for 1 h, and the supernatant was applied to Ni-NTA resin pre-equilibrated with solubilization buffer. The wash and elution buffers contained 50 mM HEPES, 300 mM NaCl, 1 mM DTT, 10% glycerol, and 0.05% DDM. The resin was washed with buffer containing 50 mM imidazole, and His_6_-MBP-MARCH5 was eluted with buffer containing 250 mM imidazole. The eluate was further purified by size-exclusion chromatography on a Superdex 200 Increase 10/300 GL column equilibrated with 20 mM HEPES (pH 7.5), 150 mM NaCl, 1 mM DTT, and 0.05% DDM. The peak fractions containing His_6_-MBP-MARCH5 were collected and used for the downstream cryo-EM studies.

### Cryo-EM sample preparation and data collection

Size-exclusion purified sample of MARCH5 was concentrated to a final concentration of ∼10 mg/mL. A 3 µL aliquot of the sample was applied to Quantifoil R1.2/1.3 200-mesh Cu holey carbon grids and plunge-frozen using a Vitrobot Mark IV with a blot time of 3.5 s, wait time of 10 s, and blot force of -2. Data collection was performed on Talos Arctica with a Falcon-4i detector operated at 200 kV at the RTSF Cryo-Electron Microscopy Facility at Michigan State University. A total of 19,103 movies, each comprising 50 frames, were collected. For both datasets, images were acquired at a pixel size of 0.867 Å, a total electron dose of ∼50 e/Å^2^, and a defocus range of -0.8 µm to -2.8 µm.

### Cryo-EM data processing and atomic model building

A total of 19,103 multi-frame movies were aligned and corrected for beam-induced motion using patch motion correction in CryoSPARC^51^. Contrast transfer function (CTF) parameters were estimated using patch CTF estimation, and template-based particle picking yielded an initial stack of 2,998,745 particles. Following 2D classification, 498,914 particles were retained for multi-class *ab initio* reconstruction in cryoSPARC. The particles were used for performing a multi-class ab-initio reconstruction in CryoSPARC. The best-resolved class, containing 192,702 particles, was imported into Relion^52^ to perform 3D classification. The 174,810 particles from the best-resolved class were subsequently re-imported into cryoSPARC for further classification, yielding a final stack of 125,278 particles. These particles were subjected to non-uniform refinement followed by local refinement using a mask encompassing only MARCH5, with C2 symmetry imposed. The resulting reconstruction had an overall resolution of 4.1 Å, as determined by the gold-standard Fourier shell correlation (FSC) criterion of 0.143.

For atomic model building, we created a hybrid model combining structural information from a model of the MARCH5 homodimer predicted by AlphaFold3^53^ with the crystallographic coordinates obtained for the RING-FrzS-CTE construct. First, the AlphaFold3 model was rigid-body fitted into the cryo-EM map using UCSF ChimeraX^54^, which we used to build the transmembrane regions of MARCH5. Then, we extracted the RING-CTE coordinates from the crystallographic model and connected them to the transmembrane domains of MARCH5 using MODELLER^55^. This complete initial model was then optimized by iterative rounds of real-space refinement in PHENIX^56^ and manual adjustment in Coot^57^. Residues 1-10, 174-189, and 195-203 were not resolved in the map and were omitted from the final model. Model stereochemistry and geometry were evaluated using MolProbity^58^, and structural figures were prepared in UCSF ChimeraX. The cryo-EM density map and the corresponding atomic coordinates have been deposited in the Electron Microscopy Data Bank and the Protein Data Bank under accession codes EMD-90693 and PDB 41AJ, respectively.

### Protein crystallization and structure determination

Crystals of RING-Frzs-CTE construct were grown at room temperature using hanging-drop vapor diffusion method by mixing equal volume (1 µL) of protein at 857 μM and reservoir solution containing 24% PEG 3350, 0.2 M NaCl, 0.1 M PIPES pH 7.0. Crystals formed within 24 h and continued to grow for several days. After 1 week, crystals were harvested by soaking in cryoprotectant containing the well solution and 20% glycerol and flash frozen in liquid nitrogen.

Diffraction data were collected at Beamline 17ID2 at the National Synchrotron Light Source II at Brookhaven National Laboratory. Data were processed with XDS and scaled using AIMKESS in the CCP4 suite^59–61^. Crystals of RING-Frzs-CTE construct diffracted to 2.22 Å resolution and belong to space group P12_1_1 with unit cell dimensions a= 38.85 Å, b= 189.93 Å, and c= 61.05 Å, and β = 108.49°. The receiver domain from Myxococcus xanthus social motility protein FrzS (PDB: 2GKG) was used as the search model, which represents 60% of RING-Frzs-CTE construct. The initial solution from molecular replacement using PHASER^62,63^ generated an interpretable electron density map. Model building and refinement was carried out using COOT^64^. The model was refined in Phenix using TLS and individual isotropic B-factor refinement, non-crystallographic symmetry restrains across the four copies in the asymmetric unit, and explicit metal-coordination restrains for the RING domain’s two zinc-binding sites. Model quality was monitored throughout refinement and validated using MolProbity^58^. The model was further optimized using PDB-REDO. The atomic coordinates and structure factors are deposited in the Protein Data Bank under accession code 40QX.

### MARCH5 activity assay

Assay conditions are as follows unless otherwise specified: 0.5 μM fluorescein-MARCH5 was mixed with 5 μM Fis1-Cy5, 40 μM ubiquitin, 0.1 μM Ube1, 0.5 μM Ube2D2, 0.5 μM creatine kinase, 20 mM creatine phosphate, and 10 mM MgAc in 20 mM Tris-HCl pH 7.5, 100 mM NaCl, 1 mM DTT, 0.05% DDM for a total volume of 19.2 µL. Samples were incubated at 37°C for 2 minutes. The ubiquitylation reaction was initiated by adding 0.8 µL of 100 mM ATP. Samples were incubated at 37° for 20 minutes with gentle shaking, followed by immediate quenching by mixing with 6.6 µL of 4x SDS-PAGE Loading Buffer.

Samples were run on a 15% acrylamide SDS-PAGE gel at 200V for 80 minutes and imaged in fluorescein (493 nm) and Cy5 (646 nm) fluorescence channels using a ChemiDoc MP Imager (Bio-Rad). Relative band intensities were plotted and quantified in ImageJ.

### Analytical Size Exclusion Chromatography

Analytical size exclusion chromatography was performed on a SEC S200 Increase 3.2/300 GL column (Cytiva 28990946) equilibrated in 20 mM Tris-HCl pH 7.5, 100 mM NaCl, 1 mM DTT, 0.05% DDM. A total of 50 µL of sample containing 0.16 mg/mL (5 μM monomer/2.5 μM dimer) MARCH5 was loaded onto the column at a flow rate of 0.1 mL/min. UV absorbance at 280 nm was detected upon elution from the column.

### Nano-DSF

To assess the interaction between the CTE peptide and MARCH5ΔCTE, we performed nano-differential scanning fluorimetry (NanoDSF) on a Prometheus NT.48 instrument (NanoTemper Technologies). MARCH5ΔCTE (0.71 µM) was incubated in the absence and presence of the CTE peptide (1 mM) in a buffer containing 20 mM HEPES (pH 7.5), 150 mM NaCl, and 0.05% DDM. Samples were loaded into standard capillaries (NanoTemper Technologies) and heated from 20 °C to 90 °C at a rate of 2.0 °C/min with excitation power of 30%. Intrinsic fluorescence at 330 nm and 350 nm were recorded, and the melting temperature (T_m_) was determined from the first derivative of the F_350_/F_330_fluorescence ratio. All measurements were performed in triplicate under identical conditions.

### Cell culture

Mar5 KO cells were generated by EDITGENE using CRISPR-Cas9 gene editing in HEK293 cells with the guide RNA sequence of gctgcagcaggaataatggt. Knockout was validated by Sanger Sequencing and Western Blot. Cells were grown in DMEM supplemented with 10% FBS and 1% Penn-Strep.

### Transfection

Control and KO cells were seeded in a 6-well plate and transfected the following day with indicated plasmids using Lipofectamine 2000 (Invitrogen) according to manufacturer’s protocol. For imaging experiments, cells were similarly seeded and transfected in 8-chamber slides. For western blotting, cells were lysed in 100 μl of 1x Laemmli buffer containing DTT 24 h after transfection. Lysates were collected in microfuge tubes, incubated at 95°C for 10 min, centrifuged at 16000 g for 3 min (room temperature), and the supernatant was analyzed by SDS-PAGE as described below.

### Western blotting

Western blot samples were obtained from the MARCH5 activity assay, or from cell lysates mixed with 3:1 with 4x SDS PAGE Loading Buffer, and run on SDS PAGE. Samples were transferred to a PVDF membrane using a Trans-Blot Turbo semi-dry transfer system (Bio-Rad). Membranes were then blocked with 5% skim milk in TBST at room temperature for 30’. Primary antibodies were applied using a 1:10,000 dilution (anti-MARCH5 and anti-β-actin), 1:5000 dilution (anti-FLAG), or 1:1000 dilution (anti-ubiquitin) in 1% milk in TBST for 1 h at room temperature or 18h at 4°C. Membranes were then washed with TBST five times, incubating for 5 minutes each time. Secondary antibodies were applied using a 1:10,000 dilution in TBST with 1% milk at room temperature for 30’, followed by five washes as before. SuperSignal West Femto Maximum Sensitivity Substrate (Thermo) was applied to the membrane and chemiluminescence was measured using a ChemiDoc MP Imager (Bio-Rad).

### Microscopy

24 h after transfection, cells were labeled in fresh medium containing 500 nM MitoTracker Red CMXRos (M7512, ThermoFisher) for 30 minutes and 200 nM Janelia Fluor 646 HaloTag ligand (GA1120, Promega) for 60 minutes. Slides were washed with 1x PBS (phosphate buffer saline) and fixed in 4% paraformaldehyde diluted in 1x PBS at room temperature for 15 min. Slides were then washed with 1x PBS and incubated in 1x PBS, 0.1 % TritonX-100 containing 1 μg/ml DAPI for 10 minutes. Slides were washed 1x with PBS and mounted in 80% glycerol. Samples were imaged using a Leica SP8 inverted confocal microscope using an oil-immersion 63x lens. Mitochondrial morphology was manually scored by a blinded reviewer in at least 150 cells across two independent replicates.

## Data availability

All data is available upon request.

## Acknowledgements

The authors wish to thank members of the Brodsky, O’Donnell, and Wohlever labs for helpful discussions and feedback on the project. This research used resources [beamline 17-ID-2] of the National Synchrotron Light Source II, a U.S. Department of Energy (DOE) Office of Science User Facility operated for the DOE Office of Science by Brookhaven National Laboratory under Contract No. DE-SC0012704.

## Funding

This work was supported by NIH grants R35GM150516(DV), R35GM147522 (KHK), and R35GM137904 (MLW). The ALS ENABLE beamlines are supported in part by the National Institutes of Health, National Institute of General Medical Sciences, grant P30 GM124169-01. The Advanced Light Source is a Department of Energy Office of Science User Facility under Contract No. DE-AC02-05CH11231.

## Author Contributions

Conceptualization: BA, DGV, DG, DV, KHK, MLW; Data curation: BA, DGV, AR, AJK, BS, DV, KHK, MLW; Formal analysis: BA, DGV, AR, AJK, BS, DV, KHK, MLW; Funding acquisition: DV, KHK, MLW; Investigation: BA, DGV, AR, AJK, DG, BS, DV, KHK, MLW; Methodology: BA, DGV, AR; Project administration: KHK, MLW; Resources: KHK, MLW; Software: Not applicable; Supervision: KHK, MLW; Validation: BA, DGV, AJK, BS, DV; Visualization: BA, DGV, DV, KHK, MLW; Writing – original draft: BA, DGV, KHK, MLW; Writing – review & editing: BA, DGV, AR, AJK, DG, BS, DV, KHK, MLW;

## Competing interests

The authors declare no competing interests

## Supplemental Figures

**Figure S1:**
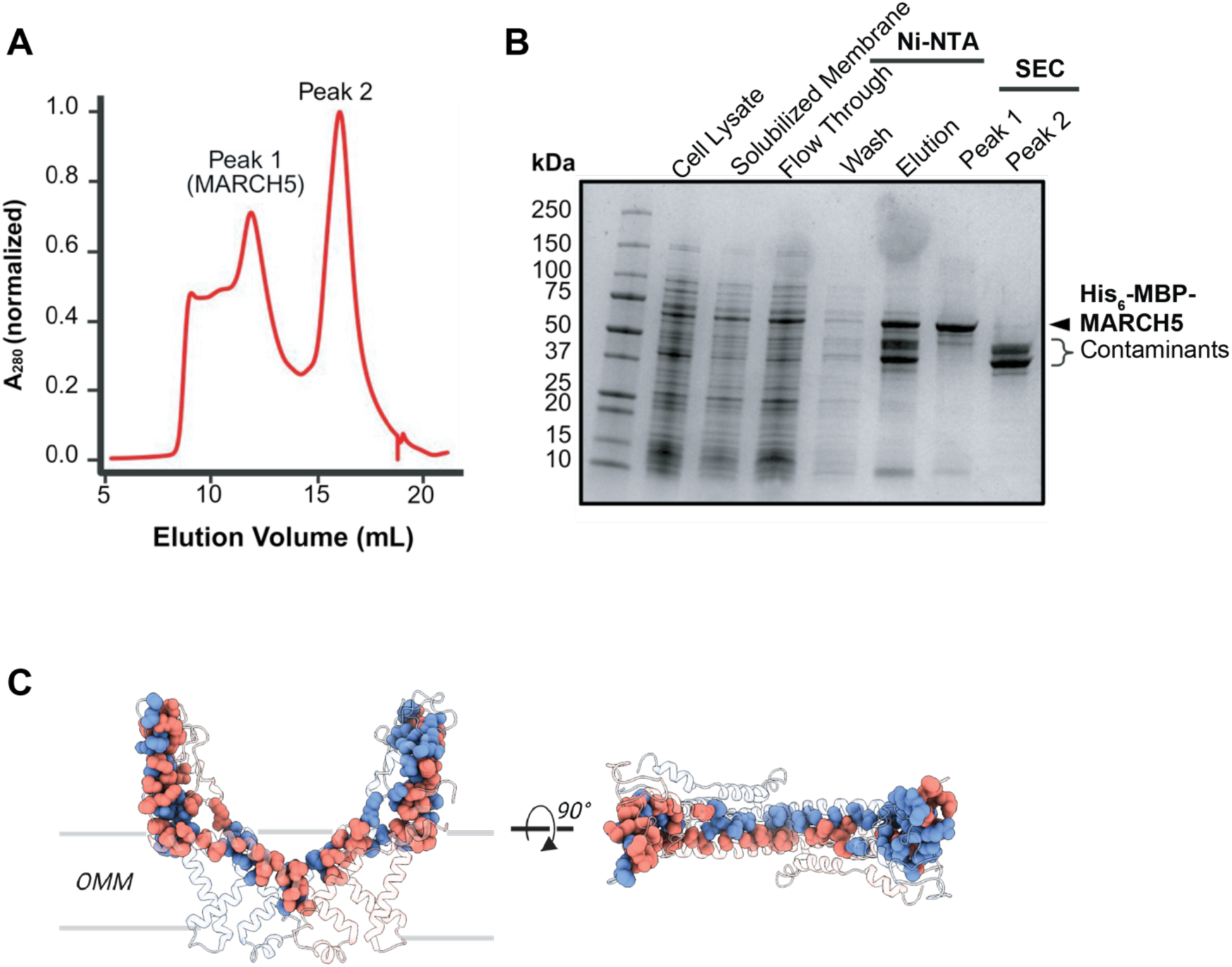
Purification of full-length human MARCH5. A) Size-exclusion chromatography (SEC) elution profile of His_6_-MBP-MARCH5 following Ni–NTA affinity purification. Two major peaks were observed, with MARCH5 eluting in peak 1. B) SDS-PAGE analysis of samples collected at different stages of purification, including cell lysate, detergent-solubilized membrane fraction, Ni-NTA affinity chromatography fractions, and SEC peak fractions. C) Dimerization interface of MARCH5. Side (left) and top (right) views of the MARCH5 homodimer, where the two protomers are shown as cartoons with residues at the dimerization interface represented as spheres

**Figure S2:**
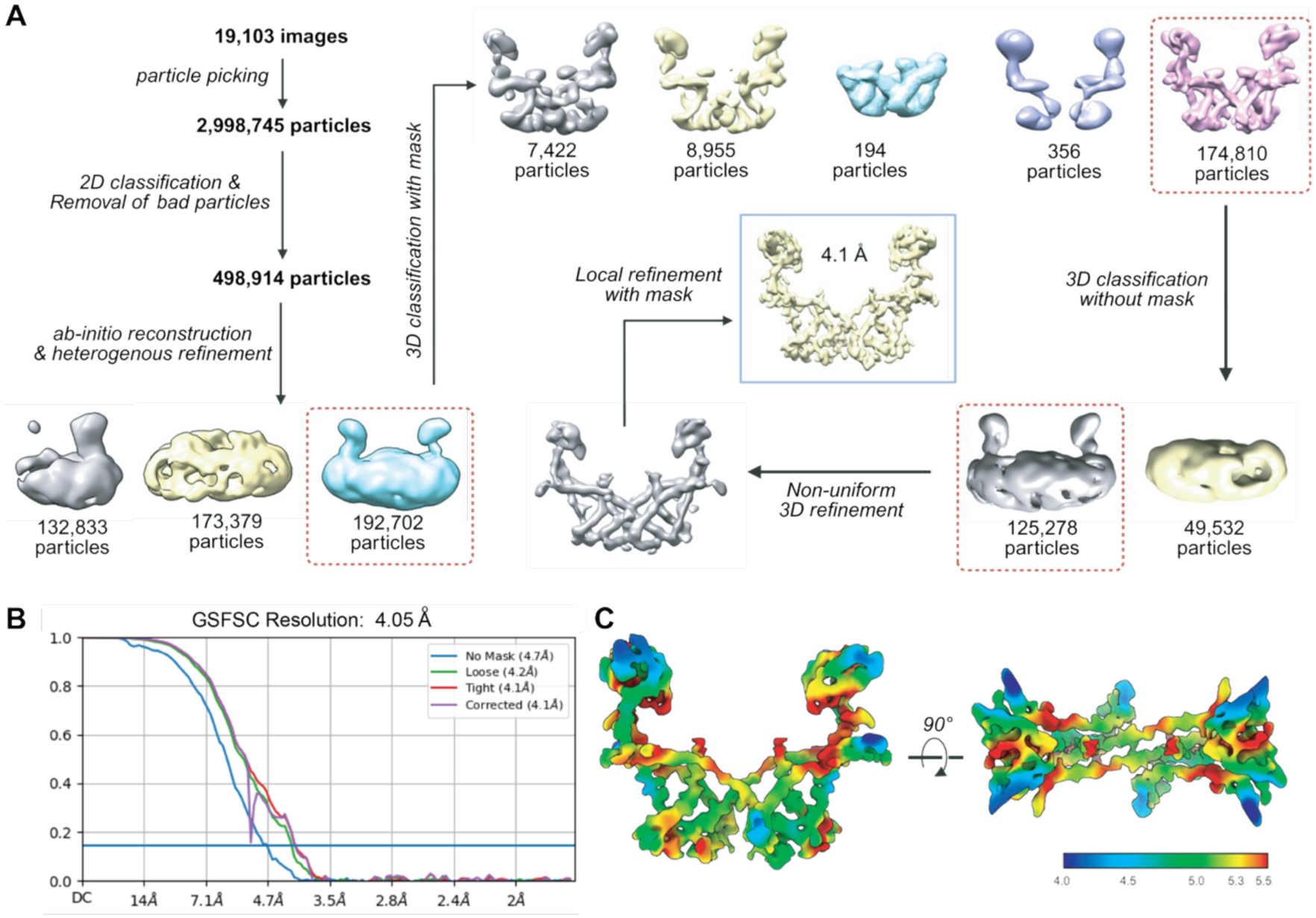
Cryo-EM data processing. A) Single-article cryo-EM data processing workflow. Dashed red boxes indicate particle classes selected for subsequent processing. B) Gold-standard Fourier shell correlation (FSC) curves of the final reconstruction. C) Cryo-EM density map colored by local resolution (Å) and shown in two orthogonal views.

**Figure S3:**
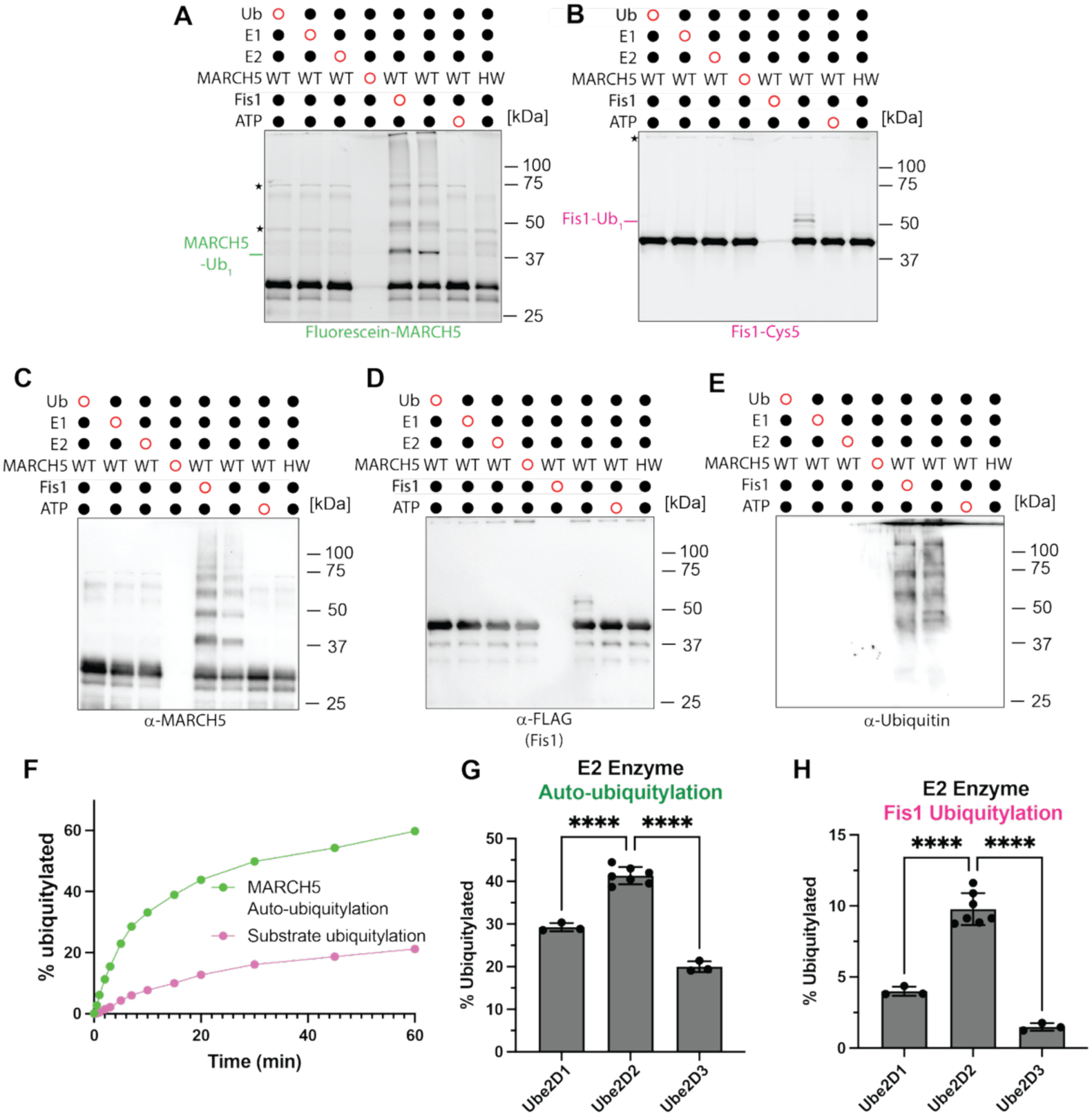
Additional controls for *in vitro* reconstitution of MARCH5 ubiquitylation activity. A) MARCH5 Ubiquitylation assay with Fis1. Gel scan in the fluorescein channel to monitor MARCH5 auto-ubiquitylation. Gel is the same as panel B and Figure 2B. Non-specific bands are labeled with a black star. B) MARCH5 Ubiquitylation assay with Fis1. Gel scan in the Cy5 channel to monitor Fis1-ubiquitylation. Gel is the same as panel A and Figure 2B. C) Anti-MARCH5 western blot. Same reaction as panel A. D) Anti-FLAG western blot. Same reaction as panel A. E) Anti-Ubiquitin western blot. Same reaction as panel A. F) Time course of MARCH5 assay. All samples were from the same reaction and were quenched at the indicated timepoints by mixing with 4x SDS PAGE loading buffer. G) Comparison of hits from E2 screen in Figure 2C shows that Ube2d2 gives the highest level of auto-ubiquitylation. One-way ANOVA with Dunnett’s post hoc test, **** P < 0.0001. H) Comparison of hits from E2 screen in Figure 2D shows that Ube2d2 gives the highest level of Fis1-ubiquitylation. One-way ANOVA with Dunnett’s post hoc test, **** P < 0.0001.

**Figure S4:**
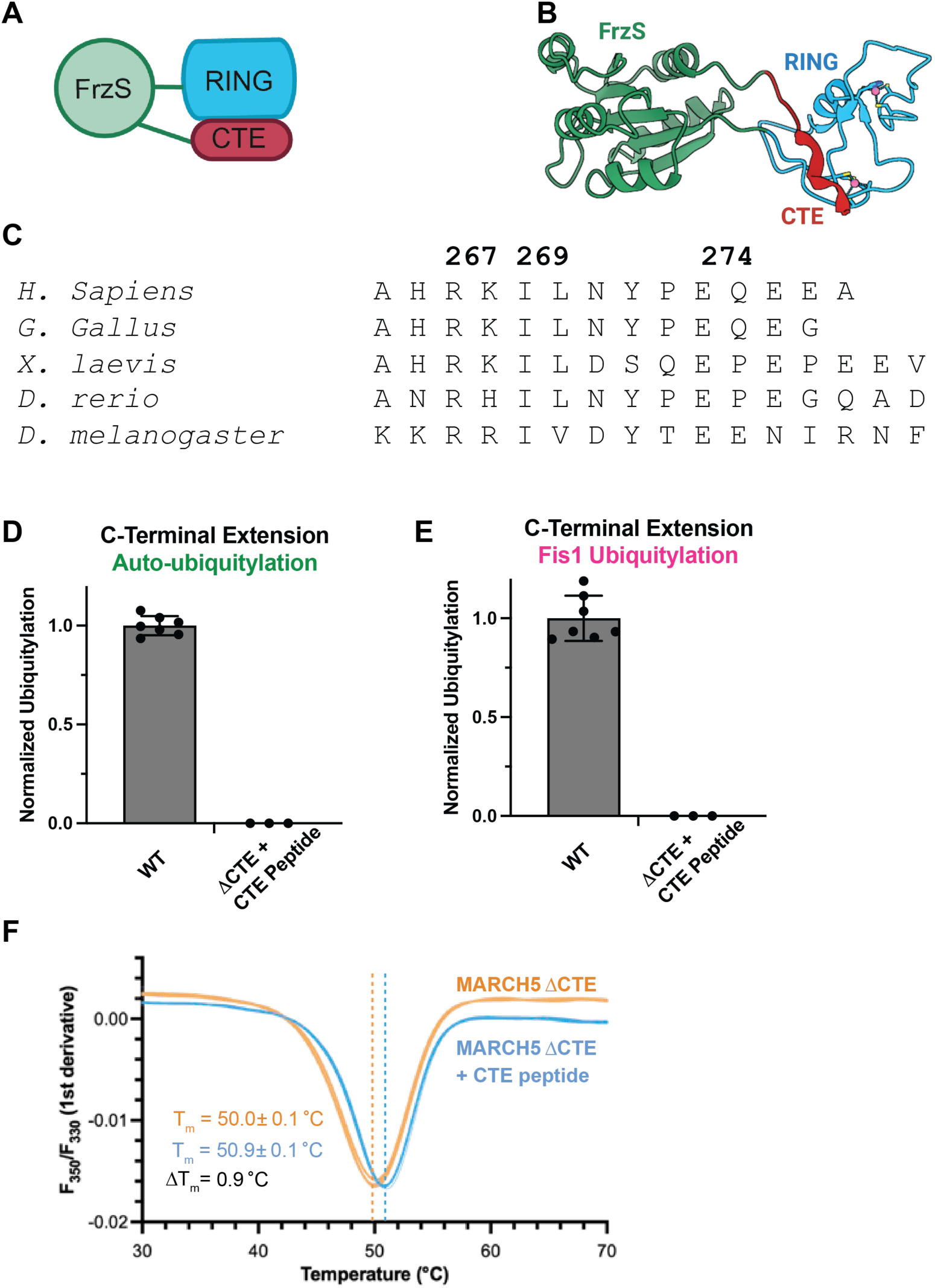
Additional controls for CTE analysis. A) Diagram showing RING-FrzS-CTE fusion construct B) Crystal structure of RING-FrzS-CTE fusion construct, colored by domain. C) Sequence alignment of MARCH5 homologs showing conservation of CTE D) Addition of 100 uM CTE peptide fails to rescue auto-ubiquitylation activity of ΔCTE mutant. Quantification of MARCH5 auto-ubiquitylation. Error bars are standard deviation from 3 separate experiments. E) Addition of 100 uM CTE peptide fails to rescue Fis1 ubiquitylation activity of ΔCTE mutant. Quantification of Fis1 ubiquitylation. Error bars are standard deviation from 3 separate experiments. F) NanoDSF thermal unfolding of MARCH5ΔCTE alone (orange) or with the CTE peptide (blue). The plot shows the first derivative of the F_350_/F_300_ fluorescence ratio, with all three replicates per sample overlaid. Dashed lines mark the mean melting temperature (T_M_), taken as the minimum of the first derivative. Addition of the CTE peptide increased the T_M_ by 0.9° C (ΔT_M_)

**Figure S5:**
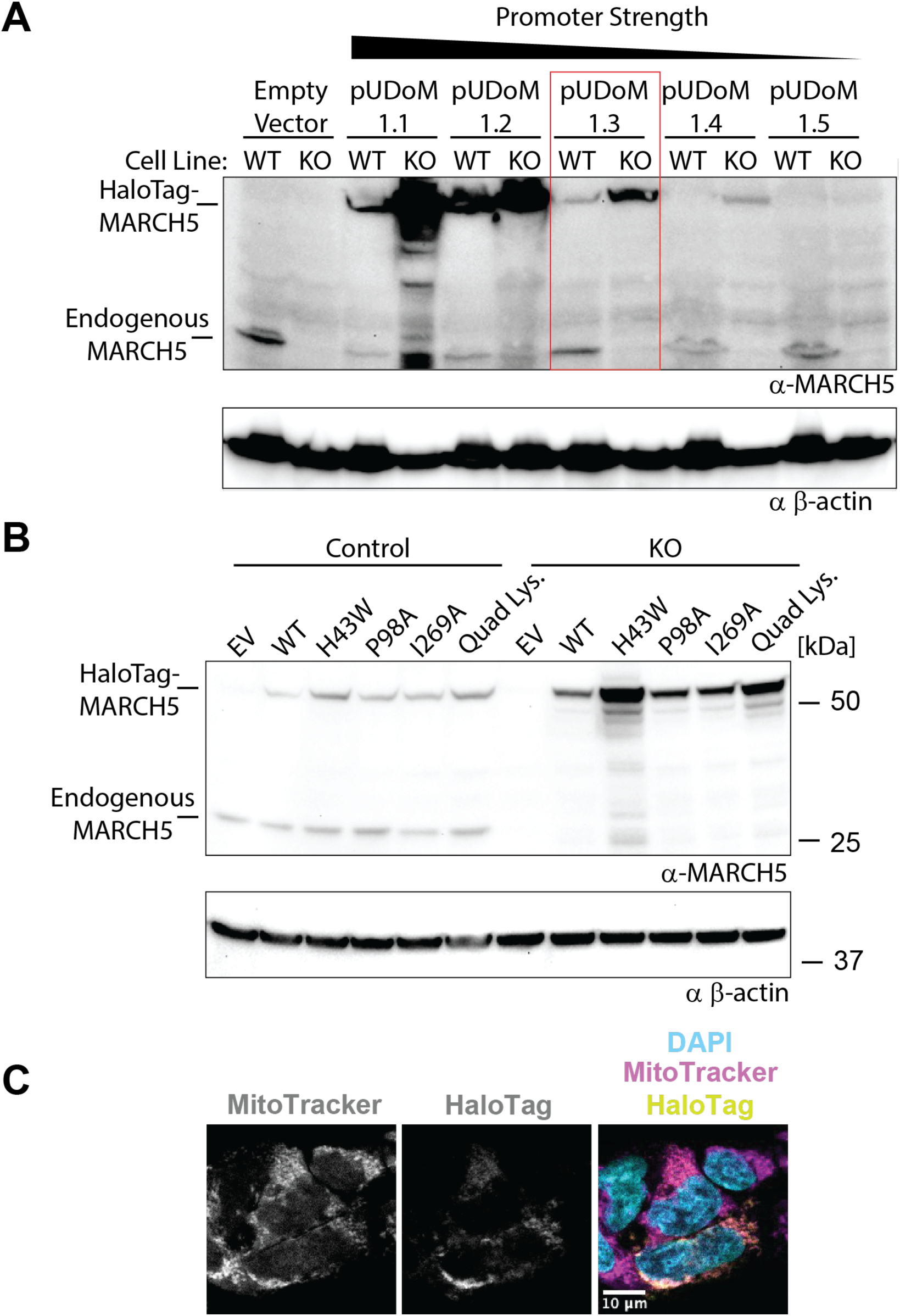
Characterization of MARCH5 knockout cells. A) WT HaloTag-MARCH5 was cloned into pUdOm vectors which modulate protein expression via systematic truncations of the CMV promoter. Transfection in MARCH5 KO and matched control cells shows that the pUdOm1.3 vector (red box) expresses MARCH5 closest to physiological levels (far left lane). B) WT control and MARCH5 KO cells were transfected with HaloTag-MARCH5 variants cloned into the pUdOm1.3 vector and expression levels were monitored by anti-MARCH5 western blot. C) Representative confocal images of WT control cells transfected with WT HaloTag-MARCH5. Mitochondria were labeled with MitoTracker Red CMXRos (magenta). HaloTag-MARCH5 was visualized by Janelia Fluor 646 (yellow). Nuclei were counterstained with DAPI (cyan).

**Table S1:**
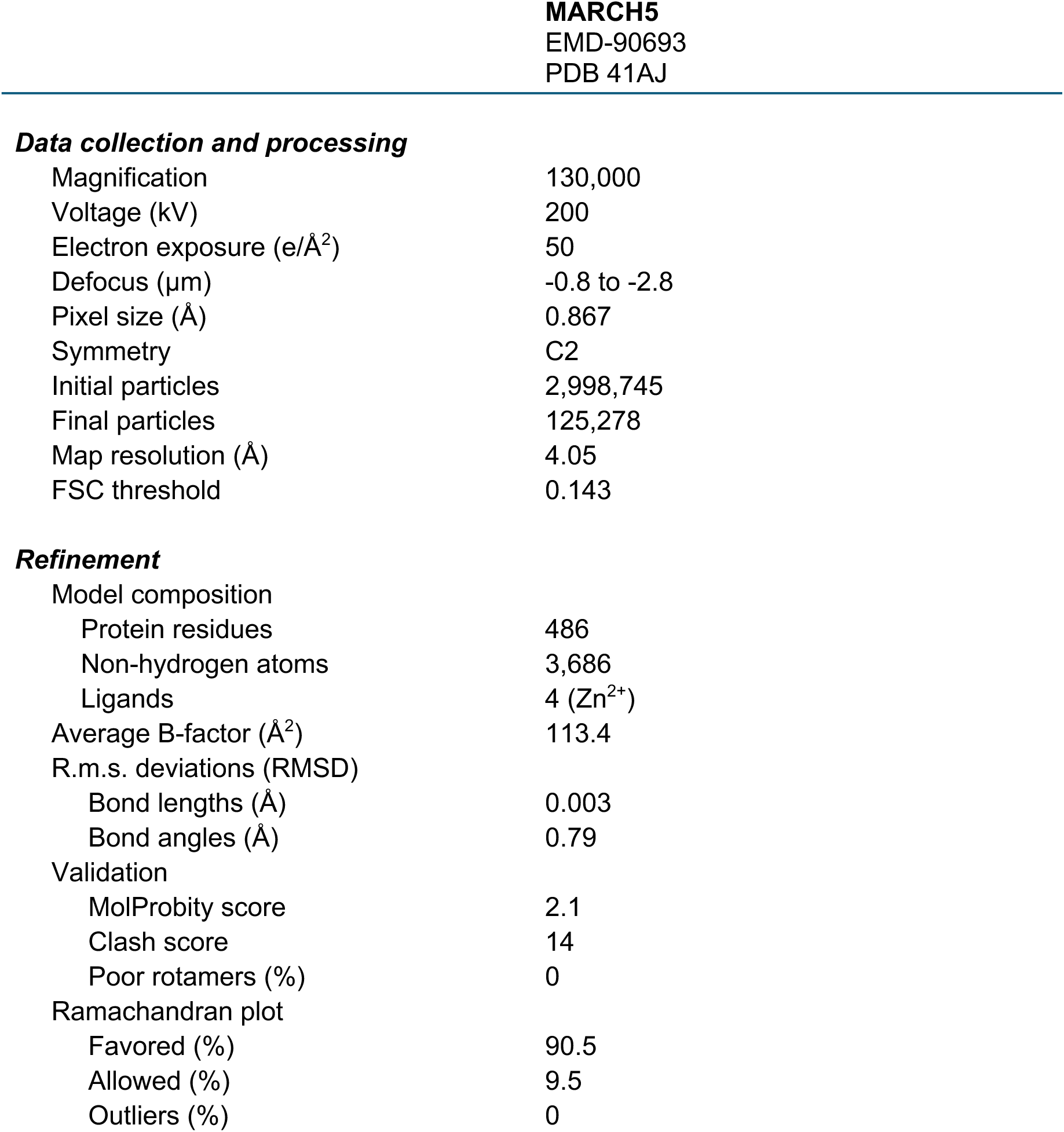
Cryo-EM data collection and refinement statistics.

|  | **MARCH5**<br>EMD-90693<br>PDB 41AJ |
|---|---|
| ***Data collection and processing*** |  |
| Magnification | 130,000 |
| Voltage (kV) | 200 |
| Electron exposure (e/Å<sup>2</sup>) | 50 |
| Defocus (µm) | -0.8 to -2.8 |
| Pixel size (Å) | 0.867 |
| Symmetry | C2 |
| Initial particles | 2,998,745 |
| Final particles | 125,278 |
| Map resolution (Å) | 4.05 |
| FSC threshold | 0.143 |
| ***Refinement*** |  |
| Model composition |  |
| Protein residues | 486 |
| Non-hydrogen atoms | 3,686 |
| Ligands | 4 (Zn<sup>2+</sup>) |
| Average B-factor (Å<sup>2</sup>) | 113.4 |
| R.m.s. deviations (RMSD) |  |
| Bond lengths (Å) | 0.003 |
| Bond angles (Å) | 0.79 |
| Validation |  |
| MolProbity score | 2.1 |
| Clash score | 14 |
| Poor rotamers (%) | 0 |
| Ramachandran plot |  |
| Favored (%) | 90.5 |
| Allowed (%) | 9.5 |
| Outliers (%) | 0 |

**Table S2:**
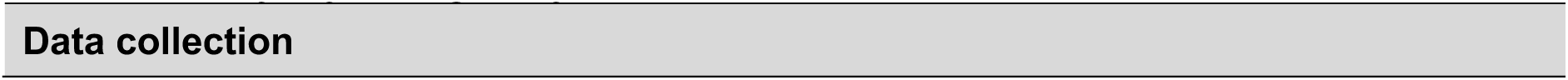
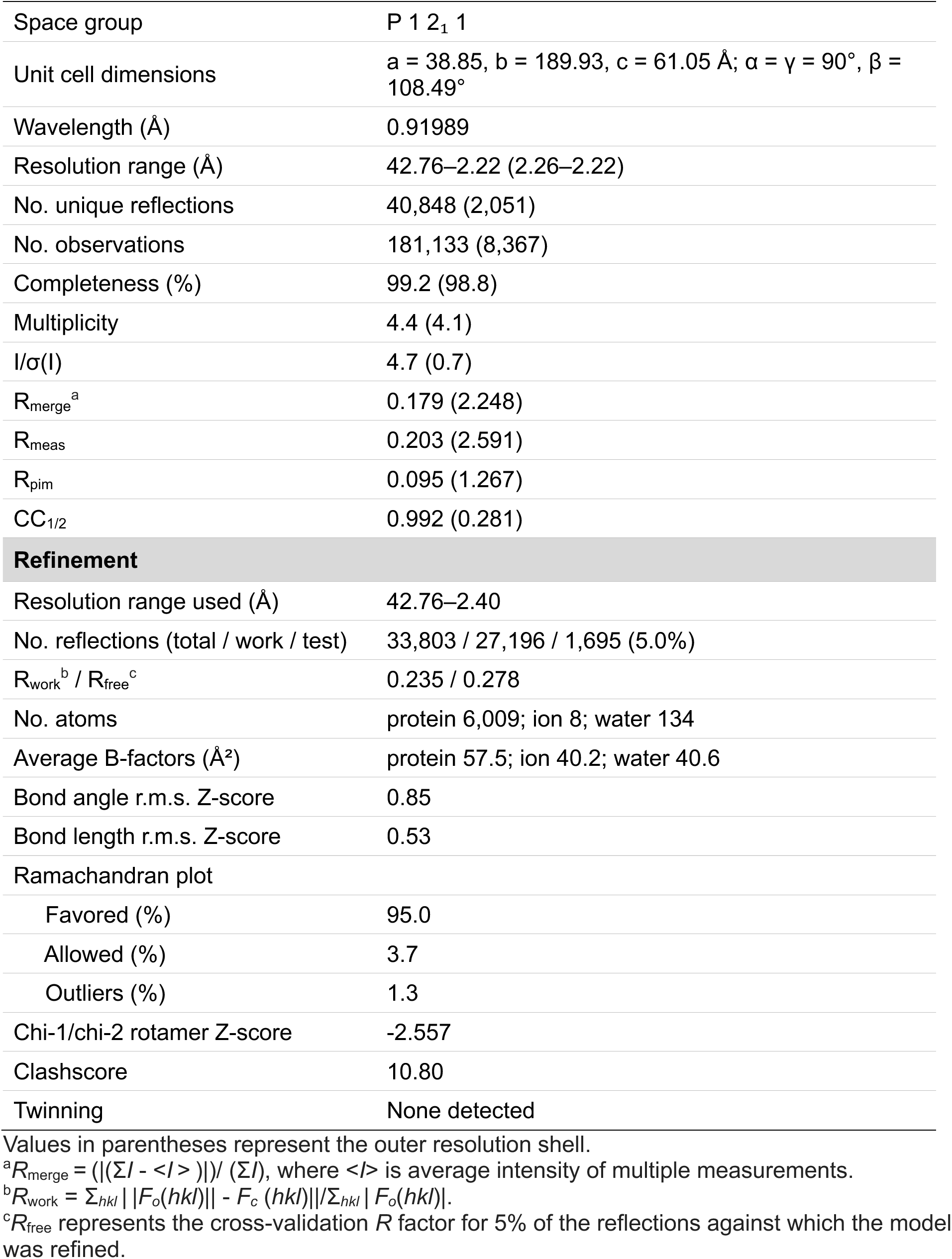
X-ray crystallography data collection and refinement statistics.

| **Data collection** |  |
|---|---|
| Space group | P 1 2<sub>1</sub> 1 |
| Unit cell dimensions | a = 38.85, b = 189.93, c = 61.05 Å; α = γ = 90°, β = 108.49° |
| Wavelength (Å) | 0.91989 |
| Resolution range (Å) | 42.76–2.22 (2.26–2.22) |
| No. unique reflections | 40,848 (2,051) |
| No. observations | 181,133 (8,367) |
| Completeness (%) | 99.2 (98.8) |
| Multiplicity | 4.4 (4.1) |
| I/σ(I) | 4.7 (0.7) |
| R<sub>merge</sub><sup>a</sup> | 0.179 (2.248) |
| R<sub>meas</sub> | 0.203 (2.591) |
| R<sub>pim</sub> | 0.095 (1.267) |
| CC<sub>1/2</sub> | 0.992 (0.281) |
| **Refinement** |  |
| Resolution range used (Å) | 42.76–2.40 |
| No. reflections (total / work / test) | 33,803 / 27,196 / 1,695 (5.0%) |
| R<sub>work</sub><sup>b</sup> / R<sub>free</sub><sup>c</sup> | 0.235 / 0.278 |
| No. atoms | protein 6,009; ion 8; water 134 |
| Average B-factors (Å²) | protein 57.5; ion 40.2; water 40.6 |
| Bond angle r.m.s. Z-score | 0.85 |
| Bond length r.m.s. Z-score | 0.53 |
| Ramachandran plot |  |
| Favored (%) | 95.0 |
| Allowed (%) | 3.7 |
| Outliers (%) | 1.3 |
| Chi-1/chi-2 rotamer Z-score | -2.557 |
| Clashscore | 10.80 |
| Twinning | None detected |

Values in parentheses represent the outer resolution shell.
<sup>a</sup>*R*<sub>merge</sub> = (|(Σ*I* - <*I* > )|)/ (Σ*I*), where <*I*> is average intensity of multiple measurements.
<sup>b</sup>*R*<sub>work</sub> = Σ<sub>*hkl*</sub> | |*F<sub>o</sub>*(*hkl*)|| - *F<sub>c</sub>* (*hkl*)||/Σ<sub>*hkl*</sub> | *F<sub>o</sub>*(*hkl*)|.
<sup>c</sup>*R*<sub>free</sub> represents the cross-validation *R* factor for 5% of the reflections against which the model was refined.

## Notes

### Competing Interest Statement

The authors have declared no competing interest.

